# Molecular diversity and maturation of inferior colliculus neurons across hearing onset

**DOI:** 10.64898/2026.12.29.777068

**Authors:** Elie D.M. Huez, Elisabeth Bauer, Michael T. Roberts, Vered Kellner

## Abstract

The inferior colliculus (IC), an evolutionarily conserved midbrain hub of sensory processing, plays key roles in auditory computations, yet due to its cellular heterogeneity, the underlying neural circuits that drive these computations have remained difficult to discern. Large shifts in activity that occur at hearing onset may further alter the cellular landscape, complicating the development of a systematic understanding of IC cell organization. To identify IC cell populations and track their gene expression patterns across postnatal development, we performed single-cell RNA sequencing (scRNA-seq) of IC tissue from mice of both sexes at ages spanning pre-hearing to adulthood. Our analysis reveals a complex hierarchy of classes and clusters of IC neurons and glia that exhibit large developmental shifts in gene expression at hearing onset. Our results provide a comprehensive map of the IC transcriptomic landscape across key developmental time points in hearing and equip future studies with the resources needed to map the neural circuits that drive auditory computations in the IC.

## Introduction

The inferior colliculus (IC) is an evolutionarily ancient midbrain center for sensory processing (Casseday and Covey 1996). In mammals, the IC plays key roles in fundamental auditory computations, including speech and vocalization processing, sound localization, and echo suppression, but it has proven difficult to determine how specific neural circuits give rise to these computations. This is largely due to the complex cellular landscape of the IC, which has impeded efforts to identify and interrogate IC neuron types (Drotos and Roberts 2024). Corroborating this, recent whole-brain transcriptomic studies in mice report that the midbrain contains some of the most diverse and least hierarchically organized cell populations in the brain (Langlieb et al. 2023; Yao et al. 2023). The central auditory system also undergoes a large shift in activity patterns at hearing onset (Sonntag et al. 2009), accompanied by changes in the properties of many auditory neurons (H. Sun et al. 2020; Scott et al. 2005). Thus, a central challenge in the auditory field and for understanding cellular diversity in the midbrain is to develop a systematic understanding of IC cell populations and how they change with sensory onset.

The complexity of IC cell populations may relate to the convergence of numerous input streams in the IC. As a nearly obligatory stop in the central auditory pathway, the IC receives most of the ascending output from the auditory brainstem, including major projections from the cochlear nucleus, superior olivary complex, and nuclei of the lateral lemniscus, as well as descending input from the auditory cortex (Winer and Schreiner 2005). The left and right hemispheres of the IC connect through the IC commissure, making the IC an important site of binaural integration (Aitkin and Phillips 1984; Saldaña and Merchán 1992; Malmierca et al. 1995). The IC also receives a variety of multisensory and neuromodulatory inputs (Lesicko et al. 2016; Chenggang Chen et al. 2018; Huey et al. 2025; Schofield and Hurley 2018). The IC in turn provides the main source of ascending auditory input to the thalamocortical system (Wenstrup 2005), makes descending projections to several auditory brainstem nuclei (Thompson 2005), and projects to brain regions like the superior colliculus (SC) and periaqueductal gray that are involved in threat detection and other survival behaviors (Frisina et al. 1997; Xiong et al. 2015; Mellott et al. 2018; Chenggang Chen et al. 2018).

The IC is made up of glutamatergic and GABAergic neurons, but unlike in many brain regions, glutamatergic and GABAergic IC neurons have proven difficult to distinguish by morphology, intrinsic physiology, or sound responses (Drotos and Roberts 2024). More recent investigations have tested whether molecular markers that identify neuron types in other brain regions have utility in the IC. These studies have identified IC neuron populations defined by the expression of vasoactive intestinal peptide (VIP) (Goyer et al. 2019), neuropeptide Y (NPY) (Silveira et al. 2020), cholecystokinin (CCK) (Kreeger et al. 2021), somatostatin (SST), and parvalbumin (PV) (M. Liu et al. 2024). Although these molecular markers have yielded valuable insights, they provide only a partial understanding of the complex neuronal landscape in the IC. Additionally, it is not yet clear whether these markers label individual neuron types, neuron classes composed of multiple types, or more complicated groupings of related neurons.

Single cell transcriptomics has transformed our understanding of many brain regions (Armand et al. 2021). The SC provides an instructive example as it neighbors the IC and is reciprocally connected to it (Mellott et al. 2018; Cover et al. 2026). The SC is a sensorimotor midbrain nucleus involved in visual computations, motor coordination, and multisensory integration (Isa et al. 2021). Foundational work demonstrated that the superficial layers of the SC contain four morphologically distinct classes of neurons that respond differently to visual stimuli (Gale and Murphy 2014). Transcriptomic studies have revealed a more complex underlying structure, showing that the SC contains upwards of two dozen neuronal clusters (Xie et al. 2021; Tsai et al. 2022; Y. Liu et al. 2023; Choi et al. 2023; Cheung et al. 2024). This more comprehensive understanding has facilitated the identification of transgenic mouse lines that can be used to interrogate the functional roles of SC circuits with much higher precision than previously possible (Chen Chen et al. 2025).

Recent studies have begun to address the transcriptomic landscape of the IC (M. Liu et al. 2026; Jie Cao et al. 2026; Jankovic et al. 2026), but how IC cell types are defined prior to hearing onset and how their transcriptional programs change in the days and weeks following hearing onset remain unclear. In the auditory brainstem, hearing onset can cause dramatic changes in the physiology, plasticity, and neuromodulation of auditory neurons and their synaptic inputs (Wu and Oertel 1987; Bellingham et al. 1998; Taschenberger and von Gersdorff 2000; Joshi et al. 2004; Scott et al. 2005; Kandler et al. 2009; Müller et al. 2019; Weimann et al. 2024). In the IC, hearing onset drives reorganization of local circuits (Sturm et al. 2014). In the SC, vision onset drives large changes in single-cell gene expression (Choi et al. 2023). We therefore hypothesized that IC cell populations undergo large changes in gene transcription at hearing onset.

Here, we used single-cell RNA sequencing (scRNA-seq) to identify the cell populations that comprise the mouse IC and how they change with hearing onset. We analyzed IC tissue collected from male and female mice at four postnatal time points spanning hearing onset and the first ten weeks of postnatal development (postnatal days (P) 10, 14, 28, and 70; hearing onset occurs at ∼P12 in mice). Our results show a diversity of neuron types in the IC that are distinct from those in the cerebral cortex. We have characterized and classified these neurons into 5 classes of excitatory neurons (encompassing 16 neuronal clusters) and 1 class of inhibitory neurons comprising 5 clusters. Developmentally, we find that the period before hearing onset is distinct from other ages in neuronal development and that the circuit stabilizes by P28.

## Results

### Single-cell RNA sequencing of the IC from development to adulthood

To generate a molecular atlas of the IC and to uncover maturational changes, we performed scRNA-seq using Chromium Mouse Transcriptome Probe Set v1.0.1 (10x Genomics). We carefully dissected and extracted the IC from P10, P14, P28, and P70 *B6.CAST-Cdh23^Ahl+^* mice (2 males and 2 females at each time point); these mice are congenic with C57BL/6 mice but carry a corrected *Cdh23* allele and therefore do not exhibit the early-onset hearing loss exhibited by C57BL/6 mice (Johnson et al. 1997). These time points were selected to represent different aspects of auditory maturation: early postnatal development before hearing onset, hearing onset, auditory plasticity, and adulthood. After cell fixation, library prep and next-generation sequencing (Illumina NovaSeq 6000) were carried out in the Advanced Genomics Core at the University of Michigan (Fig. 1A). Downstream analysis of the sequencing data was performed using a combination of Monocle 3 (Trapnell et al. 2014; Qiu et al. 2017; Junyue Cao et al. 2019), Seurat (Hao et al. 2024), and the Bioconductor suite of bioinformatics tools (Huber et al. 2015; Amezquita et al. 2020). To ensure high-quality cells without ambient RNA contamination, we used both SoupX (Young and Behjati 2020) and DecontX (Yang et al. 2020). We measured contamination by plotting *Mbp* expression, a specific marker of myelinating oligodendrocytes. After stringent quality control measures (see methods), we retained a total of 88,208 cells (17,057 from P10, 33,359 from P14, 22,951 from P28, 14,841 from P70). An average of 13,166 unique molecular identifiers (UMIs) were captured per cell (6,786 from P10, 17,536 from P14, 16,143 from P28, 12,200 from P70) and an average of 4,212 genes were captured per cell (3,513 from P10, 4,777 from P14, 4,558 from P28, 3,999 from P70; see Supp. Fig. 1B).

**Figure 1.**
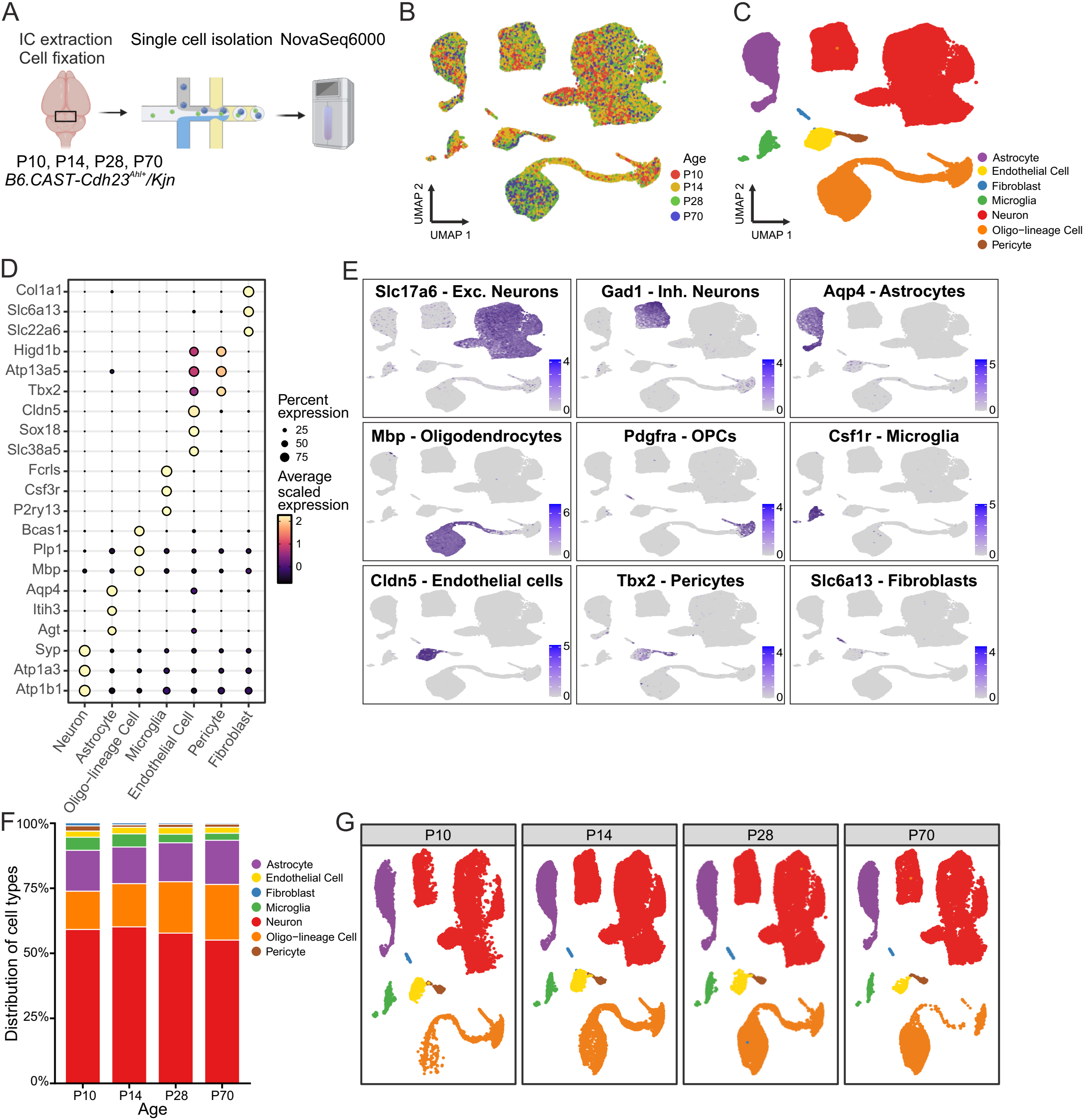
Single-cell RNA sequencing of the inferior colliculus. A) Illustration of the experiment. B) UMAP of cells from all animals colored according to age at time of collection, after data integration. C) UMAP plot of cells from all animals, integrated over ages and classified according to known markers into cell types. D) Dot plot of top DEG per cell type. E) Expression of specific marker genes for each cell type. F) Quantification of the proportion of cell type for each age. G) UMAP plot separated according to age.

### Identification of IC cell types across postnatal development

To identify cell types across developmental time points, we used the Seurat integration pipeline to integrate over ages (Fig. 1B; Supp. Fig. 1A) and plotted the cells using Uniform Manifold Approximation Projection (UMAP) plots. We then identified distinct clusters of cells, and upon further clustering using the Seurat top differentially expressed genes (DEGs), we arrived at 27 cell clusters. Based on previously described cell type markers (e.g., *Slc17a6 (Vglut2)*, *Gad1*, *Aqp4*, *Mbp*, *Pdgfra*, *Csf1r*, *Cldn5*, *Tbx2*, *Slc6a13*), we identified and classified the clusters into known cell types (neurons, astrocytes, oligodendrocyte lineage cells, microglia, endothelial cells, pericytes, and fibroblasts; Fig. 1C-E).

The proportion of neurons relative to non-neuronal cells was 58.5%, and this proportion changed slightly across developmental time points (Fig. 1F-G; P10: 59.2%, P14: 60.2%, P28: 57.8%, P70: 55.1%). Using sccomp (Mangiola et al. 2023), we found that at P10 the proportion of neurons was significantly higher than at P70 (FDR < 0.05; Supp. Fig. 1C). Additionally, we found that the proportion of oligodendrocyte-lineage cells increased through P28, consistent with prominent oligodendrocyte development and myelination occurring during the first postnatal month (Ozarkar et al. 2025). Astrocytes represented a larger proportion of cells at P70 than at P10 and P14, a pattern compatible with the postnatal expansion of astrocyte populations described in the mouse cortex (Ge et al. 2012). The proportion of microglia decreased by approximately half after P14, consistent with the developmental reduction in microglial numbers reported in the mouse brain, which peak around the second postnatal week (Nikodemova et al. 2015). The proportion of pericytes decreased by approximately half after P10.

### Markers of IC neuronal clusters

The IC contains neurons with diverse physiological and morphological properties, but it has proven difficult to classify IC neurons based on these properties alone (Drotos and Roberts 2024). We previously identified the electrophysiological (Fig. 2A) and morphological (Fig. 2C) properties of two molecularly defined IC neuronal types, NPY neurons (Silveira et al. 2020, 2024) and VIP neurons (Goyer et al. 2019). Since NPY neurons are inhibitory and VIP neurons are excitatory in the IC, we reasoned that comparing NPY and VIP neurons would provide a clear test case for whether IC neuron types can be reliably distinguished based on commonly measured physiological and morphological properties. We assembled data on 11 intrinsic physiological parameters from 209 NPY neurons and 236 VIP neurons, and 18 morphological parameters from 62 NPY neurons and 60 VIP neurons. Because some parameters are expected to highly correlate with one another (e.g., input resistance and membrane time constant), we then utilized correlation analysis to identify six electrophysiological properties and six morphometric quantifications that exhibited <0.60 correlation with one another (Supp. Fig. 2A-D). We employed principal component analysis (PCA) to visualize how neurons varied according to these physiological (Fig. 2B) and morphological properties (Fig. 2D). Using unsupervised Gaussian Mixture Model (GMM) and K-means clustering, both blind to neuron-type identity, we found that we were unable to reliably delineate NPY and VIP neurons by physiological properties (Fig. 2B, GMM Adjusted Rand Index (ARI) = 0.001, K-means ARI = 0.070) or morphological properties (Fig. 2D, GMM ARI = - 0.004, K-means ARI = 0.007). Next, we leveraged neurons for which we had both intrinsic physiology and morphology data (see methods) to determine if a combination of physiological and morphological features could delineate NPY and VIP neurons. We assembled 48 NPY neurons and 58 VIP neurons and applied the GMM approach, yet this approach was still unable to reliably delineate NPY and VIP neurons (Supp. Fig. 2E-F, Fig. 2E, GMM ARI = -0.011, K-means ARI = 0.011). These results demonstrate that even IC neuron types that differ in neurotransmitter expression can be difficult to distinguish based on physiological and morphological features.

**Figure 2.**
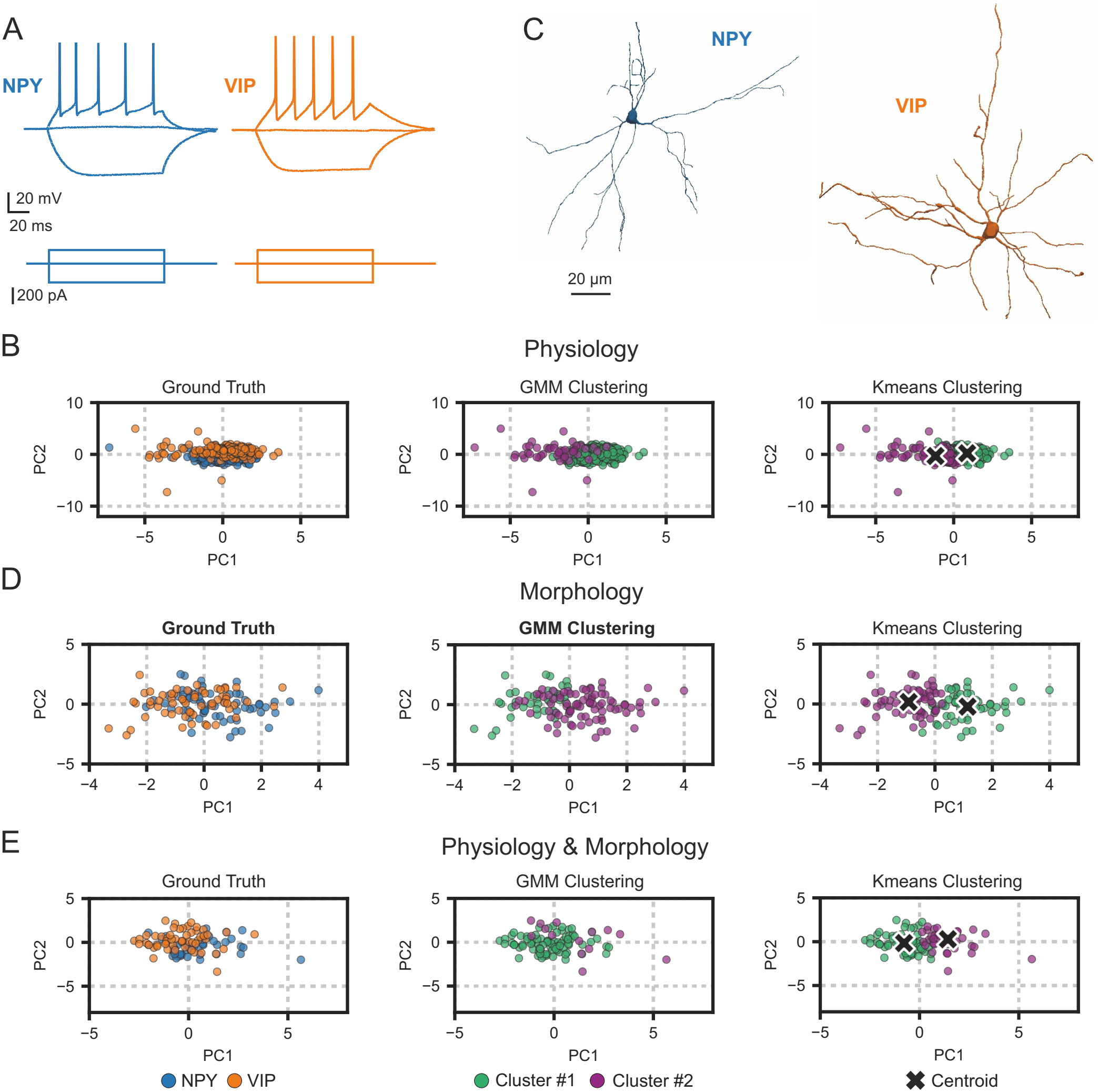
NPY and VIP neurons cannot be reliably distinguished based on their physiological and morphological properties. A) Representative NPY and VIP neuron responses to current injections made in whole-cell patch clamp recordings. B) PCA plots of NPY (blue) and VIP (orange) neurons based on their electrophysiological properties (left). When the same data were clustered by an unsupervised GMM (middle, ARI = 0.001) or K-means clustering (right, ARI = 0.070), the clusters (green and purple) did not align with ground truth. C) Representative reconstructions of NPY and VIP neuron morphology. D) PCA plots of NPY (blue) and VIP (orange) neurons based on their morphological properties (left). When the same data were clustered by an unsupervised GMM (middle, ARI = -0.004) or K-means clustering (right, ARI = 0.007), the clusters (green and purple) did not align with ground truth. E) PCA plots of NPY (blue) and VIP (orange) neurons based on a combination of electrophysiological and morphological properties (left). Clustering of the same data by unsupervised GMM (middle, ARI = -0.011) or K-means clustering (right, ARI = 0.011) showed an inability to differentiate NPY and VIP neurons based on their intrinsic features.

We therefore set out to determine IC neuronal subtypes based on their transcriptional profile. We extracted neurons from our dataset based on identification of neuronal markers and processed them separately. We clustered neurons using Seurat’s Louvain algorithm, with a resolution of 0.8 implemented based on the clustree package (Zappia and Oshlack 2018); Supp. Fig. 3A-B). This resulted in 21 neuron clusters. We classified these into excitatory (EN1-16) and inhibitory (IN1-5) neurons based on their expression of glutamate decarboxylase (*Gad1* or *Gad2*) and, to a lesser extent, on their expression of *Slc17a6*, the vesicular glutamate transporter 2 (*VGlut2*; Fig. 3A-C). Inhibitory neurons comprised 19.5% of neurons in our dataset, close to previous anatomical estimates that approximately 20–27% of IC neurons are GABAergic (Merchán et al. 2005; Oliver et al. 1994; Beebe et al. 2016). To further test the validity of our clustering method, we independently clustered the same neurons in Monocle 3, which yielded 25 clusters. Comparing the top 50 markers of each cluster (Supp. Table 1), 18 of the 21 Seurat clusters had a clear Monocle counterpart, and the GABAergic/glutamatergic split was fully preserved.

**Figure 3.**
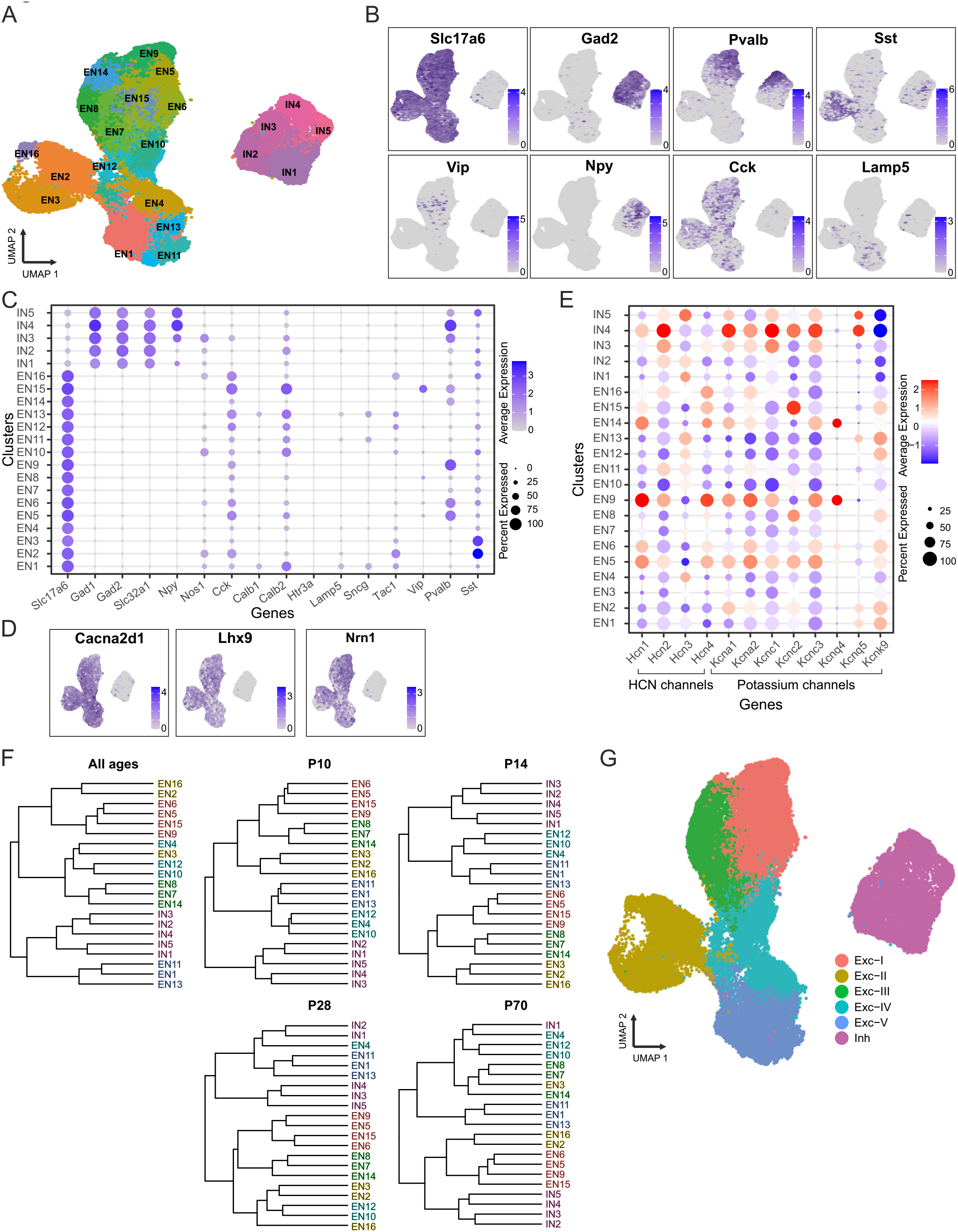
Neuronal clusters and classes in the IC. A) UMAP plot of neuronal cells, clustered into 16 excitatory clusters (EN1-16) and 5 inhibitory neurons (IN1-5) based on the absence or presence of *Gad2*, respectively. B) Dot plot of known inhibitory neuron marker genes from other brain areas showing their distribution over both excitatory and inhibitory IC neurons. C) Expression of neuronal marker genes showing the distribution over the neuronal population. D) Expression of top 3 genes distinguishing excitatory neurons from inhibitory neurons. E) Dot plot of several key ion channel genes over the neuronal clusters. F) Dendograms for excitatory and inhibitory clusters combined over all ages (left-most) and for each age. Color-coded according to the neuronal classes shown in G. G) Broad neuronal classes projected onto the neuronal UMAP.

Interneuron marker genes, known from the cerebral cortex and hippocampus, were not necessarily inhibitory in the IC (Fig. 3B-C; see Supp. Table 1 for a list of differentially expressed genes and the top marker genes per cluster). *Vip*-expressing neurons were most abundant in cluster EN15 and were confirmed to be excitatory, as we previously reported (Goyer et al. 2019). This cluster also highly expressed *Grp* (Gastrin-Releasing Peptide), *Chrna3* and *Chrnb4* (the α3 and β4 subunits of the nicotinic acetylcholine receptor; Supp. Fig. 3C & 4G), suggesting that they might excite NPY neurons through the release of GRP (van den Pol et al. 2009) and confirming our observation that they can respond to acetylcholine through activation of α3- and β4-containing nicotinic receptors (Rivera-Perez et al. 2021). *Npy*-expressing neurons were inhibitory, as we have previously shown (Silveira et al. 2020, 2024), and were present in all inhibitory clusters except IN2, with notably higher expression in IN3-5. Cholecystokinin-expressing (*Cck*) neurons, which are inhibitory in the cortex, were found to represent a large proportion of excitatory clusters in the IC, as previously reported in Mongolian gerbils (Kreeger et al. 2021), with varying levels of expression across clusters. Of interest, the highest-expressing *Cck* cluster was also the *Vip* cluster (EN15), suggesting transcriptional similarities to neurons that express both *Vip* and *Cck* in the cerebral cortex (He et al. 2016). The following additional interneuron marker genes known from cerebral cortex were found to be exclusively excitatory in the IC: *Lamp5*, *Sncg*, *Tac1*, and *Calb1*. *Sst* was expressed in many clusters to varying degrees but most pronounced in excitatory clusters (EN2 and EN3). This suggests that mouse models targeting these cell types should be used with caution and the neurotransmitter identity of the cells should always be confirmed for each brain area. *Htr3a* was not found in our dataset. *Nos1*, *Calb2*, and *Pvalb* appeared in both excitatory and inhibitory clusters. The results for *Pvalb*-expressing and *Sst*-expressing neurons confirm recent reports (M. Liu et al. 2024; Tomioka et al. 2026; M. Liu et al. 2026) and were additionally validated by us using Hybridization Chain Reaction Fluorescence *in situ* Hybridization (HCR FISH; Supp. Fig. 5; Supp. Table 2). Cells expressing *Pvalb* were limited at P10 but increased to adult levels by P14, while *Sst*-expressing cells decreased significantly between P10 to P70 (Supp. Fig. 5A). At P10 the proportion of excitatory and inhibitory *Pvalb*-expressing cells was 50%, while after P10 the proportion of *Vglut2* positive cells was qualitatively larger. The majority of *Sst*-expressing cells were excitatory (∼85%), and this remained stable throughout development (Supp. Fig. 5B).

*Vglut2* is the only known excitatory neuron marker in the IC (Ito et al. 2011), but VGLUT2 protein is not a useful immunolabeling target for excitatory IC neurons as it is primarily found in axon terminals (Altschuler et al. 2008). We therefore decided to use our transcriptomic data to identify additional markers for glutamatergic IC neurons. To this end, we performed differential gene expression analysis using FindMarkers between excitatory and inhibitory neurons within our dataset and set stringent criteria to ensure high expression in excitatory neurons and low expression in inhibitory neurons (see methods). Using this approach, we found that *Cacna2d1*, *Lhx9*, and *Nrn1* fulfill these criteria (Fig. 3D). We then examined the expression of these genes using the Allen Brain Cell (ABC) Atlas platform (Yao et al. 2023), confirming that these genes could serve as markers for IC excitatory neurons in future studies.

To further explore our neuronal clusters in comparison to other datasets, we used MapMyCells (Daniel et al. 2026), a tool provided by the ABC Atlas, to classify our neurons using hierarchical correlation mapping based on their previously assigned classifications, as defined in (Yao et al. 2023). We applied a filter to retain bootstrap probabilities ⩾ 0.75 and excluded classifications with fewer than 120 cells. Most neurons corresponded to IC neurons (Supp. Fig. 6G); specifically, excitatory supertypes IC Tfap2d Maf Glut_1, 2, 3, 4 & 6, and inhibitory supertypes IC Six3 En2 Gaba_1 & 4. Additionally, a few clusters with fewer than 205 neurons were classified as: PAG Pou4f3 Glut_2, PAG-SC Pou4f1 Zic1 Glut_1, PAG Pou4f2 Glut_1, SCiw Pitx2 Glut_3, suggesting similar lineage with nearby brain regions. Overall, the correspondence of our data with the ABC Atlas should facilitate comparisons across studies. At the same time, our in-depth analysis of the IC and inclusion of developmental stages provide insights not available in the Allen dataset.

### Expression of channels and receptors in IC neurons

Ion channels and neurotransmitter receptors shape the functional roles of neurons. We therefore examined their expression across the 21 neuron clusters (Fig. 3E and Supp. Fig. 4). Expression patterns were complex, consistent with the heterogeneous physiology of IC neurons (Peruzzi et al. 2000; Sivaramakrishnan and Oliver 2001; Ono et al. 2005). Key results are highlighted below.

**Figure 4.**
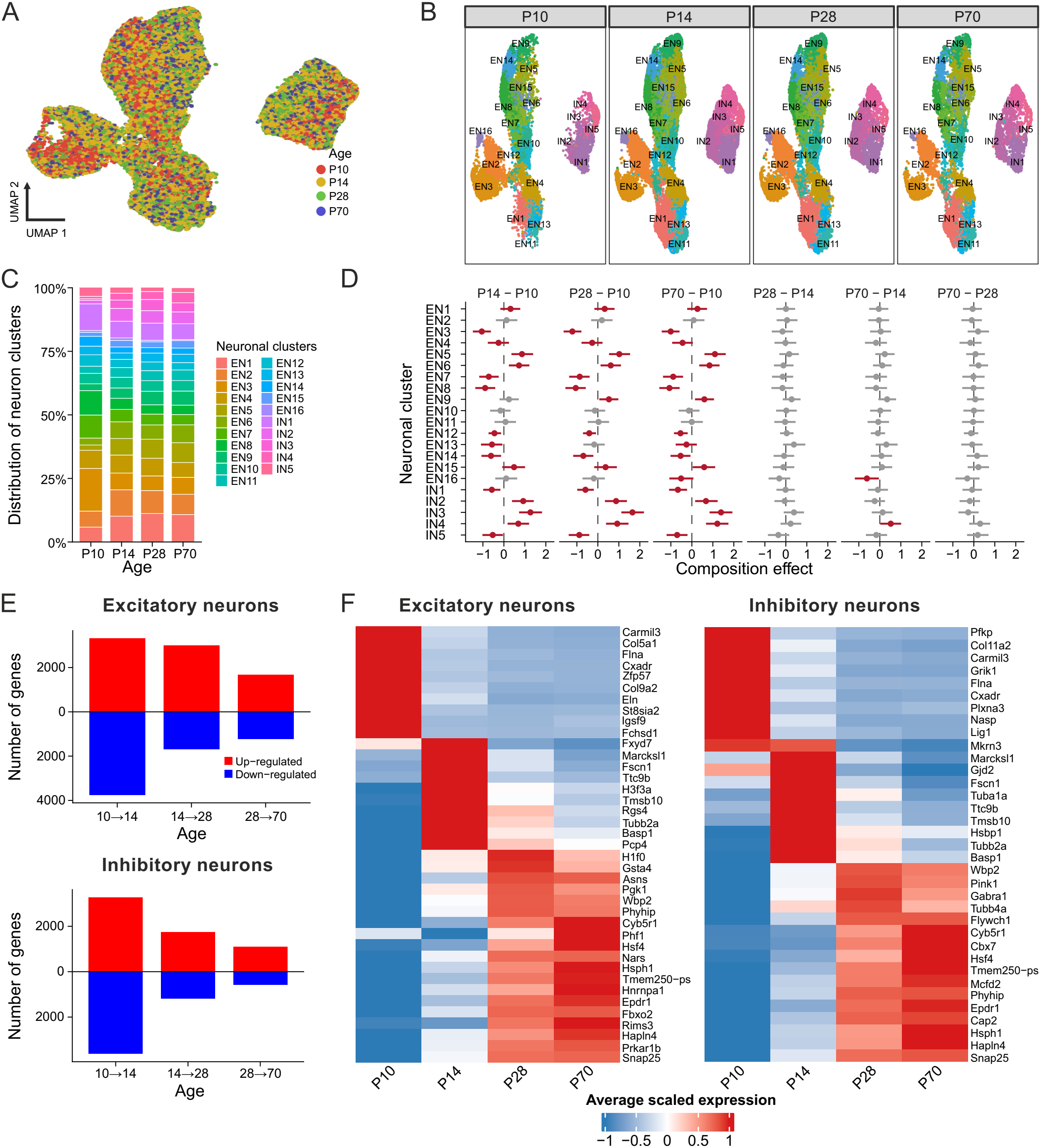
Age-dependent changes in neurons. A) UMAP of neurons from all animals colored according to age at time of collection, after data integration. B) UMAP plots of neurons separated according to age, with clusters denoted. C) Distribution of clusters over the different ages. D) Sccomp results for the distribution of neuronal clusters between the ages shown on top. Points represent posterior means and lines 95% credible intervals. Red: FDR < 0.05; Grey: FDR ≥ 0.05. E) Number of differentially expressed genes between the ages denoted on the axis for excitatory (left) and inhibitory (right) neurons separately (using FindMarkers - |LogFC| > 0.1; p < 0.05). F) Heat map showing the top differentially expressed genes for each age compared to all other ages for excitatory (left) and inhibitory (right) neurons separately (using FindAllMarkers -|LogFC| > 0.25; p < 10-50).

Expression of the HCN channel genes, *Hcn1* – *Hcn4*, varied across clusters (Fig. 3E), in line with previous reports (Koch and Grothe 2003; Koch et al. 2004; Naumov et al. 2019). Notably, EN5, EN6, EN9, EN14, and IN4 highly expressed *Hcn1*, the low-voltage-activated K^+^ channel genes *Kcna1* and/or *Kcna2* (Kv1.1, Kv1.2), and the high-voltage-activated K^+^ channel genes *Kcnc1* – *Kcnc3* (Kv3.1 – Kv3.3). In auditory brainstem neurons, HCN and Kv1 channels are commonly co-expressed where fast membrane properties support temporal coding (X.-J. Cao and Oertel 2011; Golding and Oertel 2012; Ordiway et al. 2025), and Kv3 channels support high-frequency firing (Kaczmarek and Zhang 2017). These clusters may therefore contain neurons that contribute to temporally precise computations in the IC.

*Kcnq4* and *Kcnq5*, which encode channels mediating the subthreshold, neuromodulator-sensitive M-current (Wang and Li 2016), had restricted expression: *Kcnq4* was high only in EN9 and EN14, and *Kcnq5* was highest in IN4 and IN5 (Fig. 3E). *Kcnq4* is also expressed in cochlear outer hair cells and several auditory nuclei, and its mutations are associated with the autosomal dominant form of deafness, DFNA2 (Kubisch et al. 1999; T. Kharkovets et al. 2000; Tatjana Kharkovets et al. 2006). Additional K^+^ channel genes are shown in Supp. Fig. 4A.

Among voltage-gated Ca^2+^ and Na^+^ channel genes (Supp. Fig. 4B, C), *Cacna1a* (Cav2.1), *Cacna1b* (Cav2.2), and *Scn2a* (Nav1.2) were broadly expressed. *Scn8a* (Nav1.6) was expressed in many clusters, with highest levels in EN5, EN9, EN14, and IN3 – IN5. *Scn8a* mutations have been associated with susceptibility to audiogenic seizures (Wengert et al. 2021) and with hearing loss in Cloth-ears mice (Mackenzie et al. 2009).

AMPA receptors that lack GRIA2 and contain GRIA3 and/or GRIA4 have fast kinetics and are associated with fast postsynaptic responses in the auditory brainstem (Gardner et al. 2001; Rubio et al. 2017; García-Hernández et al. 2017). *Gria2* was detected in all clusters, but its expression was low in several excitatory and all inhibitory clusters, especially IN2 – IN4 (Supp. Fig. 4F). *Gria3* was high in IN4 and IN5, and *Gria4* was high in IN5, suggesting that these clusters may exhibit fast AMPA receptor-mediated EPSCs. Several clusters also expressed *Cacng2*, which encodes the AMPA receptor regulatory protein stargazin (Supp. Fig. 4B).

Among NMDA receptor genes, *Grin2d* was broadly expressed, whereas *Grin2c* was found in a low percentage of neurons across multiple clusters (Supp. Fig. 4E). GRIN2C/D-containing receptors are less susceptible to Mg^2+^ block and slower than the more common GRIN2A/B-containing receptors. These results extend our recent finding that GRIN2D-containing receptors mediate slow NMDA currents at resting potential in VIP neurons (corresponding to EN15), and that blocking GRIN2C/D-containing receptors in vivo reduces spontaneous and sound-evoked firing in the IC (Drotos et al. 2025).

GABA_A_ receptor subunit genes were highly expressed across clusters, whereas glycine receptor subunit genes were more restricted (Supp. Fig. 4I), consistent with the more limited sources of glycinergic input to the IC (Choy Buentello et al. 2015; Moore and Trussell 2017; Mellott et al. 2022; Haragopal et al. 2023). Genes encoding subunits typical of synaptic GABA_A_ receptors (*Gabra1* – *Gabra3*, *Gabrb2*, *Gabrb3*, and *Gabrg2*) were generally high in all clusters. *Gabra4* and *Gabra5*, associated with extrasynaptic receptors and tonic inhibition (Braat and Kooy 2015; Treviño et al. 2025), were notably high in EN1, EN5, EN10, and EN15. *Gabre* and *Gabrq* were almost exclusive to EN13 and could serve as markers for this cluster. *Glra1* and *Glrb*, which encode the subunits comprising most adult glycine receptors (Dutertre et al. 2012), were expressed in all clusters but to varying extents, with *Glra1* highest in EN5, EN9, EN11, EN14, and EN16 (Supp. Fig. 4I). *Glra3* was highest in clusters with generally low *Glra1*, suggesting complementary expression. *Glra3* is also expressed in the cochlea and auditory brainstem (Dlugaiczyk et al. 2008; Sato et al. 2000), and its loss impairs auditory brainstem responses (Dlugaiczyk et al. 2016; Tziridis et al. 2017). Our results suggest that its role in auditory processing extends to the midbrain.

The IC has among the highest levels of cholinergic receptors in the brain (Morley and Happe 2000; Gahring et al. 2004), but their cellular distribution has been largely unclear. The common nicotinic subunit genes *Chrna4*, *Chrnb2*, and *Chrna7* were expressed in most clusters, with low *Chrna4* in inhibitory clusters (Supp. Fig. 4G), as previously reported (Sottile et al. 2017). *Chrna3* and *Chrnb4* were restricted to a few clusters and highest in the *Vip*-expressing cluster EN15 (Supp. Fig. 3C), consistent with our finding that VIP neurons express α_3_β_4_* nAChRs (Rivera-Perez et al. 2021). Among muscarinic receptor genes, *Chrm1* was strongly expressed in a few clusters, mostly EN2, *Chrm2* and *Chrm3* were more widespread, and *Chrm5* was rare. *Chrm4* was not detected, possibly reflecting a probe issue.

Other G protein-coupled receptor genes also showed cluster-specific patterns (Supp. Fig. 4H). The adenosine receptor gene, *Adora1*, was expressed in all clusters but was high in EN5 and EN15. The dopamine receptor gene, *Drd2*, was high in EN2 and EN6, identifying these neurons as potential targets of dopaminergic input from the subparafascicular thalamic nucleus, which modulates IC activity through D2 receptors (Hoyt et al. 2019; Nevue et al. 2015). Among serotonin receptor genes, *Htr1a* was expressed in select clusters, *Htr2a* was almost exclusive to GABAergic neurons, especially IN4 and IN5, consistent with a recent report (Galindo et al. 2026), and *Htr2c* was widespread. The cannabinoid receptor gene, *Cnr1*, was high in several clusters, while *Cnr2* was mostly absent. All clusters expressed combinations of metabotropic GABA (*Gabbr1*, *Gabbr2*) and glutamate (*Grm1 – Grm8*) receptor genes. Of these, *Grm2* and *Grm3* were the most restricted, with *Grm2* mostly in EN1 and EN10 – EN13 and *Grm3* mainly in IN3 – IN5.

### Broad neuronal classes in IC

To group neuronal clusters into broader classes, we built hierarchical dendrograms from cluster-averaged expression data, both for all ages combined and for each age separately. We defined classes as groups of clusters that were consistently recovered across trees and shared marker genes (Fig. 3F-G; Supp. Table 3). This approach separates relationships that are stable across development from those that change with age. Glutamatergic clusters formed five classes. Three of them (Exc-I to Exc-III) were closely related, and two (Exc-IV and Exc-V) had more distinct transcriptional profiles.

The Exc-I class (EN5, EN6, EN9, EN15) was recovered at every age and shared *Npy1r*, *Shox2*, and *Nrgn*. *Npy1r* is expressed by roughly 80% of IC glutamatergic neurons, and activation of Y_1_ receptors reduces recurrent excitation in the IC (Silveira et al. 2023). Exc-I is therefore likely to contain the main glutamatergic targets of local NPY signaling. Within this class, EN15 is the *Vip* cluster described above. In addition to the fast-firing channel profile described above, EN5 and EN9 expressed *Pvalb*, *Syt2*, *Scn4b*, and neurofilament genes. Together, these suggest large neurons with thick axons, resurgent sodium currents, and fast synchronous release. EN9 was additionally enriched for *Kcnk15* and *Spp1* and showed high *Glra1* expression. Although not unique to EN9, this is consistent with strong glycinergic input, which in the IC comes mainly from the ascending lemniscal pathway and is concentrated in the central nucleus (Choy Buentello et al. 2015). Based on this combination of features, we predict that EN9, and possibly EN5, are large lemniscal principal neurons of the IC central nucleus (discussed further below). EN6 expressed a combination of synapse-organizing and secreted signaling molecules, including *Cbln1*, *Ndnf*, and *Pthlh*. Although EN6 shares the fast-firing channel profile of EN5 and EN9, it lies close to EN15 in the dendrograms and, like EN15, expresses *Chrna3* and *Chrnb4*. EN6 may therefore represent a non-VIP glutamatergic population that combines fast membrane properties with sensitivity to cholinergic input.

The Exc-II class comprised EN2 (*Sst, Ppp1r1b, Penk, Tac1*), EN3 (*Bcl11a, Sst, Nmbr*) and EN16 (*Pdyn, Shisa8, Sfrp2, Cnr1*). All three shared *Kcnj4* and *Prex1*, pointing to common molecular components involved in membrane excitability and receptor-to-Rac signaling, respectively. EN2 was consistently adjacent to either EN3 or EN16 in the dendrograms. Excitatory *Sst* expression in two clusters is consistent with recent evidence that most Sst+ IC neurons are glutamatergic and project to the auditory thalamus (M. Liu et al. 2026, 2024; Tomioka et al. 2026). Exc-II is unusually rich in genes encoding neuropeptides (*Sst, Penk, Tac1, Pdyn*) and in components of neuromodulatory signaling: *Ppp1r1b* (DARPP-32), a key mediator of dopamine signaling, and the cannabinoid receptor *Cnr1*. Neuropeptides such as somatostatin, enkephalin, and substance P are more prevalent in the IC cortices than in the central nucleus (Wynne and Robertson 1997; Coote and Rees 2008). Indeed, our HCR FISH results for *Sst* show a prevalence in these regions (Supp. Fig. 5A). We therefore predict that Exc-II neurons are enriched in the dorsal and lateral cortices. There they could form a peptidergic output stream to the auditory thalamus, which is strongly regulated by neuromodulators. EN2 and EN3 also expressed *Bcl11b* and *Bcl11a*, respectively. These transcription factors are linked to projection-neuron identity in other brain regions (Arlotta et al. 2005; Woodworth et al. 2016), which suggests the two *Sst* clusters may differ in their projection targets.

The Exc-III class (EN7, EN8, EN14) shared the transcription factors *Meis1* and *Zbtb16*, together with *Cpne7*, and was recovered in four of five trees (Fig. 3F). EN7 expressed *Foxp2*, *Ikzf2*, and *Ndst4*, matching Foxp2+ IC glutamatergic subclasses as shown in a recent preprint (Jankovic et al. 2026). EN8 expressed *Chrna3* and *Chrna7*, suggesting sensitivity to cholinergic input. EN14 combined *Zbtb16* with *Syt2*, *Maf*, shared the fast-firing channel profile with EN5 and EN9, and shared high *Kcnq4* expression with EN9. This suggests that fast-firing physiology arises in at least two transcriptionally distinct glutamatergic classes, perhaps because different transcription factor programs converge on similar electrophysiological phenotypes. Exc-I, Exc-II and Exc-III grouped at P10 and P14, and again at P28 together with EN10 and EN12. They form a major glutamatergic supergroup that we predict corresponds largely to IC principal neurons projecting to the auditory thalamus.

The Exc-IV class was centred on EN10 (*Npffr1, Rxfp3, Adcyap1, Nos1*) and EN12 (*Fibcd1, Crhr2, Cck, Tacr3, Oprd1*). These two clusters shared *Sstr2* and *Pde11a* and paired in four of five trees. The defining feature of this class is a large set of receptors for neuromodulators linked to arousal and stress: relaxin-3 (*Rxfp3*), neuropeptide FF (*Npffr1*), CRH (*Crhr2*), tachykinins (*Tacr3*), opioids (*Oprd1*), and orexin (*Hcrtr1*). Exc-IV neurons may therefore adjust auditory processing according to behavioral state. EN10 also expressed the signaling molecules *Adcyap1* (PACAP) and *Nos1*, suggesting it can itself act as a local modulator. *Cck* expression in EN12 suggests it overlaps with the excitatory CCK neurons of the IC (Kreeger et al. 2021). EN4 (*Gpc5, Otof, Kcnn3*) was associated with this class at P10 and P14 but had the least stable position overall. *Gpc5* also marks an IC central nucleus-enriched excitatory subtype in a recently published adult dataset (M. Liu et al. 2026). Together with *Kcnn3* (SK3), which supports slow afterhyperpolarizations and spike-frequency adaptation, this suggests that EN4 is a distinct principal-neuron type in the IC central nucleus that does not cleanly belong to any single class.

Finally, the Exc-V class (EN1, EN11, EN13) was the most stable grouping, recovered with identical topology at every age. It shared *Sncg*, *Islr2*, *Mab21l2*, and *Igfbp5* and expressed a dorsal-midbrain transcription factor code: *Pou4f1/2* and *Barhl2* in EN1; *Pou4f3*, *Neurod2*, and *Ebf1–3* in EN11; and *Dlk1* and *Esr1* in EN13. This transcription factor code resembles that of the SC more than that of the other IC glutamatergic classes. *Pou4f3* is expressed in the intercollicular nucleus, IC, SC, and periaqueductal gray (Parmhans et al. 2021), suggesting that Exc-V neurons may occupy the IC cortices or the border with neighboring dorsal-midbrain structures. Because Exc-V is equally stable at P70, it is unlikely to be a transient immature state. We predict instead that it is a distinct glutamatergic lineage, possibly involved in multisensory integration in the IC shell. EN1 also expressed *Cartpt*, *Calb1*, and *Calb2*, and EN13 expressed the hormone receptors *Esr1* and *Prlr*. These features suggest further specializations within the class, including possible sensitivity of EN13 to sex hormones.

All five GABAergic clusters expressed components of the midbrain GABAergic selector program (*Gata2, Gata3, Tal1, Sox14, Six3*) (Achim et al. 2014). This indicates a shared developmental origin from the midbrain GABAergic lineage rather than distinct embryonic sources. Their branching order differed between ages, and adjacent clusters shared many marker genes (15– 19 of the top 50 DEGs in each pair). We therefore treat them as a single class of five types, arranged along a transcriptional gradient rather than as discrete subclasses. At one end, IN1 (*Uncx, Otx2, Sox2, Car8, Cbln4*) and IN2 (*Emx2, Tfap2b, Nppc*) shared *Otx2*, *Uncx, Tfap2b* and *Car8*. At the other end, IN4 (*Crhbp, Pvalb, Spp1, Nefh*) and IN5 (*Adarb2, Myh7b, Col11a1*) shared *Crhbp, Megf11, Myh7b* and *Adarb2*. IN3 (*Six3, Sox21, Otx1, Pla2g5*) lay between them, sharing *Otx2, Uncx,* and *Car8* with IN1 and IN2, and *Six3, Sox21, Npy,* and *Hapln1* with IN4.

This gradient closely parallels the anatomical classification of IC GABAergic neurons. Anatomically, these neurons fall into four subtypes defined by soma size and by two extracellular markers: perineuronal nets and dense perisomatic rings of VGLUT2+ terminals (Beebe et al. 2016; Schofield and Beebe 2019). IN4 shows the clearest correspondence. Its fast-firing channel profile (see above) and expression of *Pvalb, Syt2, Vamp1,* and *Scn1b*, together with *Nefh* and *Spp1*, indicate large neurons with thick, fast-conducting axons. Expression of the perineuronal net component *Hapln1* fits the large GABAergic neurons that carry both a perineuronal net and a VGLUT2 ring. These cells make up nearly a quarter of GABAergic neurons in the central nucleus and project to the medial geniculate body (Ito et al. 2009; Beebe et al. 2016). We therefore predict that IN4 corresponds to these large tectothalamic GABAergic projection neurons, which are positioned to provide fast feedforward inhibition to the auditory thalamus. IN3 and IN5 also expressed genes for perineuronal net components (*Hapln1* in IN3 and *Bcan* in IN5), and IN5 expressed *Kcnc3* and *Maf*. These two clusters may therefore correspond to medium-sized GABAergic neurons that carry perineuronal nets. In contrast, IN1 and IN2 lacked net-associated and fast-spiking genes. As IN1 is the largest GABAergic cluster, IN1 and IN2 are good candidates for the small “GAD-only” cells, which lack both markers and are the most numerous GABAergic subtype in every IC subdivision (Beebe et al. 2016).

The five types also differed in their likely neuromodulatory and signaling properties. *Npy* was detected in four of the five clusters (IN1, IN3, IN4 and IN5) but not in IN2. This is consistent with the broad NPY+ GABAergic population of the IC (Silveira et al. 2020, 2024). It also suggests that NPY neurons, previously defined as a single class of GABAergic stellate cells, span several transcriptomic types. IN3 additionally expressed *Nos1*, consistent with the nitric oxide signaling described in the IC cortices (Coote and Rees 2008), and may represent an NPY/NOS1 GABAergic type in the IC shell. IN2 was the only *Npy*-negative cluster. Instead, it expressed the natriuretic peptide precursor *Nppc* and the Wnt-pathway genes *Lef1*, *Wnt2b* and *Wls*. *Lef1* and *Cabp7* were also expressed in the Exc-V glutamatergic class, raising the possibility that IN2 and Exc-V neurons share a regional origin in the dorsal IC or at the border with neighboring dorsal-midbrain structures. Monoamine receptor expression also differed across the class: *Adra1a* was found in IN1 and *Htr2a* in IN4 and IN5, whereas *Htr2c*, which was widespread across IC neurons, was most prominent in IN2. Serotonergic and noradrenergic inputs may therefore act on GABAergic populations through different receptors. Finally, the nociceptin precursor *Pnoc* was expressed in four of the five clusters (all except IN3), indicating a widespread but previously unappreciated peptidergic signal within IC inhibitory circuits.

The relationships between classes changed with age. At P10, the main division of the dendrogram separated GABAergic from glutamatergic clusters. At P14 and P28, the GABAergic clusters instead grouped with the Exc-V class and EN4 (at P14, also with EN10 and EN12). At P70, clusters sharing a nuclear-transcript-rich profile (EN3, EN4, EN7, EN8, EN10, EN12, EN14 and IN1) formed one branch. In contrast, the composition of the robust classes (Exc-I, Exc-III, Exc-V and the EN10–EN12 core) was largely preserved from P10 to P70. This indicates that P10 establishes the cell types themselves, while the transcriptional distances between them continue to change during the hearing-onset and post-critical-period window.

### Developmental changes in neuronal gene expression

A strength of our study, compared to other recent IC sequencing studies (Jie Cao et al. 2026; M. Liu et al. 2026; Jankovic et al. 2026), is our inclusion of multiple developmental ages and both sexes. Despite integrating the data over ages (Supp. Fig. 1A), we still observed distinct differences in cell composition (Fig. 1G) and in neuronal cluster composition (Fig. 4A-D) as a function of age. The proportion of inhibitory neurons increased from P10 to P14 and then remained relatively stable (P10: 16.79%, P14: 19.73%, P28: 20.66%, P70: 20.38%). By examining the distribution of clusters across developmental ages (Fig. 4C-D) using sccomp, we found that most changes occurred between P10 and all other ages. IN1 and IN5 decreased with older age, while IN2-4 increased. IN4 also increased between P14 and P70. For excitatory clusters, some increased (EN1, EN5, EN6, EN9, EN15) and decreased (EN3, EN4, EN7, EN8, EN12, EN13, EN14) after P10. EN2, EN10, and EN11 were stable throughout all ages. EN16 decreased at P70 compared to P14 and P10. These results suggest that after hearing onset, neuronal identities stabilize into distinct clusters, but beforehand, they are still shifting.

These differences in cluster distributions prompted us to perform differential gene expression (using MAST; (Finak et al. 2015); see methods) across ages within the excitatory and inhibitory neurons separately (irrespective of clusters). As with cluster distribution, the most differentially expressed genes (DEGs; Supp. Table 4) were found when comparing P10 to all the other ages for both excitatory and inhibitory neurons (Fig. 4E). P14 was distinct from the other ages as well, while P28 and P70 were the most similar to each other (Fig. 4F). These results suggest that, before and immediately after hearing onset, distinct transcriptional programs change in neurons in the IC. We used the Molecular Signatures Database (MSigDB) (Subramanian et al. 2005; Liberzon et al. 2011, 2015; Castanza et al. 2023)) to perform gene set enrichment analysis (GSEA) for the top 100 genes that were upregulated at each age compared to the other ages (Supp. Table 5 for top 10 terms at each age). At P10, excitatory neurons showed enrichment for terms involved in transport such as ‘transmembrane transport’ as well as ‘cell junction organization’. Inhibitory neurons at this age were enriched for terms related to organization such as ‘synapse organization’ and ‘cell projection organization’. At P14, both excitatory and inhibitory neurons were involved in ‘oxidative phosphorylation’. At P28, excitatory neurons showed enrichment for terms associated with ‘establishment of localization in cell’, ‘myelin sheath’, and ‘cellular responses to stimuli’. Inhibitory neurons shared the latter two terms but also included ‘neuron projection’ and ‘axon’. At P70, both excitatory and inhibitory neurons showed enrichment for the terms ‘establishment of localization in cell’ and ‘postsynapse’; excitatory neurons also showed enrichment for terms such as ‘intracellular transport’ and ‘cell junction organization’. Additionally, inhibitory neurons had terms associated with ‘neuron markers’. These GSEA terms suggest a flow from the organization of neurons at P10, to the establishment of metabolic components at P14, addition of myelin components at P28, and then postsynaptic and transport at P70.

### Glia cells in IC and their developmental trajectory

Glia are known to differ between brain areas (Spitzer et al. 2019; Tan et al. 2020; O’Dea and Hasel 2025). Recently, we have shown that despite performing conserved functions, astrocytes in the IC and SC differed in their expression of mGluRs and thereby their ability to sense neuronal glutamate release (Kellner et al. 2026). Therefore, we set out to examine our dataset for developmental changes in specific glia populations. Our dataset contained glial cells in varying proportions: Oligodendrocyte lineage (OL) cells comprised the largest group (15,735 cells), then astrocytes (13,367), microglia (3,685), endothelial cells (2,192), pericytes (1,105), and fibroblasts (521). We performed differential gene expression analysis for OLs, astrocytes, and microglia and identified distinct proportions of DEGs over the developmental time points (Supp. Table 6). In OLs, the number of DEGs was similar across ages (Fig. 5A top), suggesting continuous development of OLs throughout this time span, consistent with the literature showing that they continue to proliferate and differentiate throughout life (Ffrench-Constant and Raff 1986). MBP (myelin basic protein) clearly increased starting at P14 as expected (Fig. 5A bottom; (Ozarkar et al. 2025). GSEA using MSigDB on the up-regulated genes between ages shows that at P10 the OLs are involved in RNA and DNA processes; at P14 they regulate neuronal development and projections; at P28 the terms involve myelination, and at P70 they are back to neuron projections (Supp. Table 7). Future studies should separate the different subtypes of OLs (Heo et al. 2025) and examine their age-dependent DEGs.

**Figure 5.**
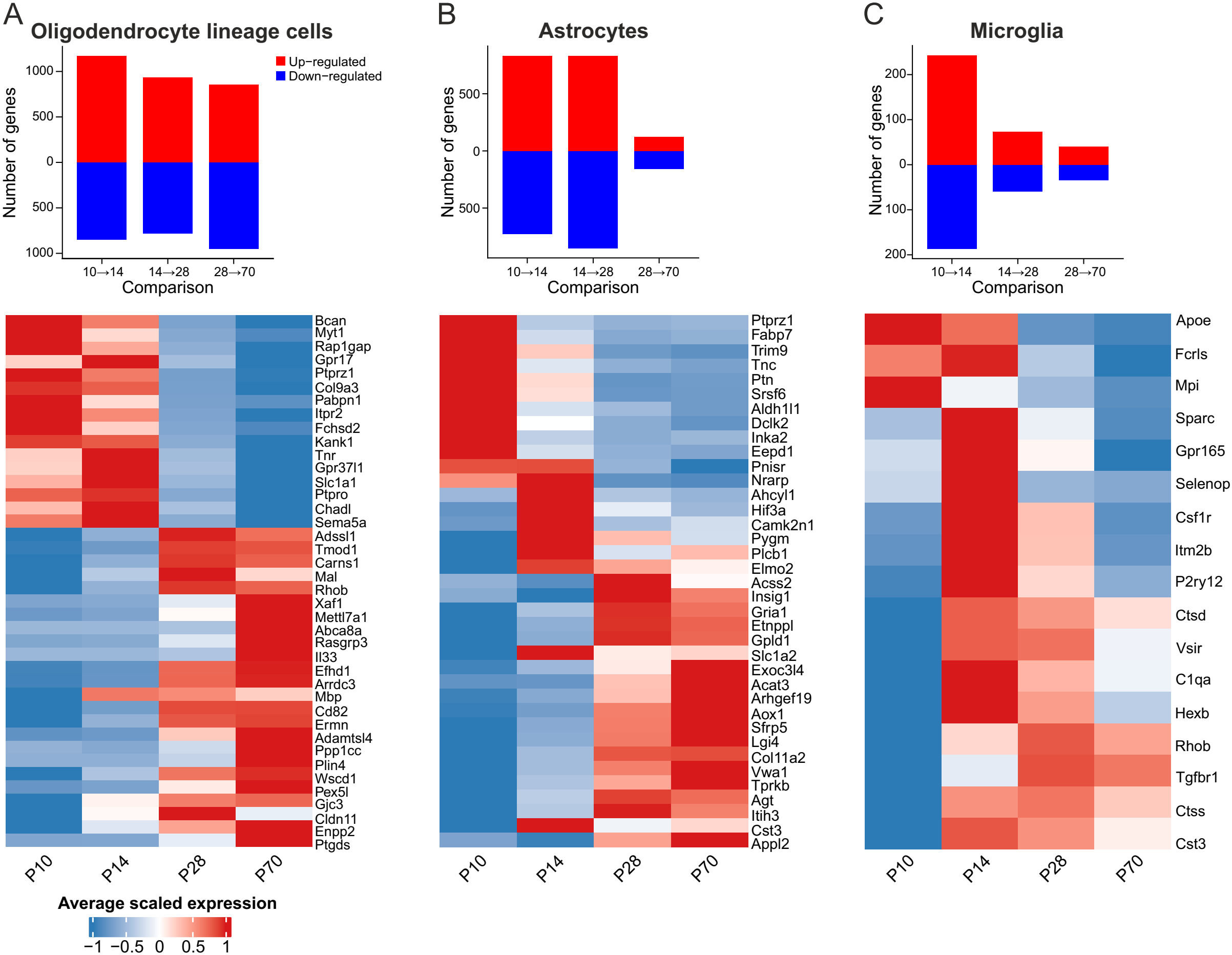
Age-dependent changes in glial cells. Top, number of differentially expressed genes between the ages denoted on the axis for oligodendrocyte lineage cells (A), astrocytes (B) and microglia (C); using FindMarkers - |LogFC| > 0.1; p < 0.05. Bottom, heat maps showing the top differentially expressed genes for each age compared to all other ages for oligodendrocyte lineage cells (A), astrocytes (B) and microglia (C); using FindAllMarkers - |LogFC| > 0.25; p < 10^-50^.

When examining DEGs in astrocytes, we observe the highest number of DEGs before P28, followed by fewer between P28 and P70 (Fig. 5B top), consistent with the current literature that astrocyte maturation is complete by P21 (Bushong et al. 2004). At P10, the upregulated genes compared to all other ages (Fig. 5B bottom), such as *Ptprz1*, *Fabp7*, *Tnc*, and *Aldh1l1*, have been shown to be developmentally regulated (Clarke et al. 2018; Eaker et al. 2026), though the latter has also been shown to be stably expressed across ages (Farhy-Tselnicker et al. 2021). Interestingly, *Grm3*, the gene encoding the metabotropic glutamate receptor 3, which we have shown to be involved in neuron-astrocyte coordination of signaling during development (Kellner et al. 2021, 2026), was upregulated at P10 compared to all other ages and downregulated in P14, P28 and P70 (Supp. Table 7), contrary to what was shown in the cerebral cortex and hippocampus (W. Sun et al. 2013). At P14, genes such as *Cst3* (Cystatin 3), *Slc1a2* (glutamate transporter GLT-1) and *Sparcl1* (coding for hevin) were especially upregulated at P14, corresponding to previous developmental observations (Clarke et al. 2018; Wadle et al. 2018; Kucukdereli et al. 2011). GSEA using MSigDB on the top 100 upregulated genes (Supp. Table 7) showed that at P10 astrocytes were involved in neuronal development and cell projection morphogenesis; at P14, cell-cell signaling; at P28, metabolic processes, and at P70, in addition to metabolism, regulation of transport. Future studies should compare our IC astrocytes with those in other brain regions, since astrocytes exhibit heterogeneous profiles (Batiuk et al. 2020) and may have developed specialized adaptations to accommodate fast-spiking requirements of the auditory system.

In microglia, most DEGs were observed between P10 and P14 (Fig. 5C top), consistent with previous reports suggesting that microglia mature by P14 (Bennett et al. 2016). Known microglia associated genes such as *Gpr165*, *P2ry12* and *Csf1r* were upregulated at P14 (Fig. 5C bottom). GSEA on the upregulated genes at each age (Supp. Table 7) showed comparable immune-related terms across ages with a few differences: at P10 ‘vesicle mediated transport’, at P14 ‘cell surface’, at P28 ‘positive regulation of multicellular organismal process’ and ‘cell activation’, at P70 ‘cell activation’ and ‘regulation of immune system process’.

### Sex differences in IC cell types

To assess sex differences, we sequenced the IC of two male and two female mice per age group (Supp. Fig. 7A). We recovered more cells from females than from males at all ages except P10 (P10: F 8,219, M 8,838; P14: F 18,242, M 15,117; P28: F 13,060, M 9,891; P70: F 9,190, M 5,651). Because the number of cells recovered varied considerably between individual samples, we attribute these differences to sample processing rather than biology. Cell-type proportions did not differ significantly between the sexes, either across all ages or within each age group (sccomp: Mangiola et al., 2023; Supp. Fig. 7B).

We initially used the same single-cell differential gene analysis strategy as we did for the developmental time points, however, we found that, except for sex-chromosome genes, our DEGs had very small log fold changes (< 1). Therefore, we decided to compare males and females using pseudobulk expression of all cells per animal (edgeR quasi-likelihood, *glmQLFit*; Lund et al. 2012; Lun et al. 2016). In multidimensional scaling (limma, *plotMDS*), samples were strongly separated by age and sex. After removing all genes on chromosomes Y and X-inactivation escape genes, the separation by sex largely disappeared and samples separated mainly by age (Supp. Fig. 7C). Correspondingly, after excluding sex-chromosome genes, no gene differed between the sexes at FDR < 0.10.

Because differences in less abundant cell types may be diluted in whole-tissue pseudobulk, we next analyzed neurons, astrocytes, oligodendrocyte-lineage cells and microglia separately (pseudobulk per animal; n = 2 per sex per age). In every cell type, the Y-linked genes *Ddx3y*, *Uty*, *Kdm5d* and *Eif2s3y* were expressed only in males, and the X-inactivation escape genes *Kdm6a*, *Kdm5c* and *Eif2s3x* were higher in females (Supp. Table 8 S2). For autosomal analyses, we excluded Y-linked and X-escape genes. Across all ages combined, no autosomal gene differed between the sexes in neurons (FDR < 0.10). In astrocytes, 55 genes differed (FDR < 0.10; Supp. Table 8 S3), and 50 of them kept the same direction at P10, P28, and P70. Many of the genes more highly expressed in females encode components of the endoplasmic reticulum and secretory pathway (e.g., *Rpn1*, *Surf4*, *Tmem59*, *Amfr*, *Fkbp10*), as does the secreted protein *Mfge8*, pointing to a possible sex difference in astrocytic protein processing or secretion. *Bmp7*, a morphogen involved in glial differentiation, was also higher in females, whereas the glucose transporter *Slc2a3* (GLUT3) and *Col11a2* were higher in males. Most of these genes are expressed at similar levels across glial types, and their differences were also present in OLs and microglia but not in neurons, suggesting a sex difference shared by glia. Fewer autosomal differences were detected in OLs (19 genes) and microglia (5 genes), the latter based on few cells per animal.

Based on our hypothesis that sex differences emerge after puberty, we tested neurons specifically at P70. 139 autosomal genes differed between the sexes (FDR < 0.10). Of these, 125 were robust to all sensitivity analyses and not associated with markers of non-neuronal cells. Of these, 94 were not shifted in astrocytes or oligodendrocyte-lineage cells from the same animals and represent candidate neuron-specific sex differences in adulthood (Supp. Table 8 S4). Several are of interest for auditory processing or sex-hormone signaling. *Kcnip4*, a Kv4 channel-interacting protein that regulates A-type potassium currents and thereby neuronal firing, was higher in females; *Gabrr2*, encoding the ρ2 subunit of GABA_A_ receptors, was higher in males, and *Adra1a* (α1A-adrenergic receptor) was higher in females, suggesting possible sex differences in inhibitory and neuromodulatory signaling. Neuroglobin (*Ngb*), a neuronal globin implicated in protection against hypoxic and oxidative stress and reported to be regulated by estradiol, and *Serpina3n*, a serine protease inhibitor linked to inflammatory and stress responses, were both higher in females. The androgen receptor (*Ar*) was modestly higher in females.

Several neuron-specific candidates (*Lamp5*, *Sncg*, *Nfix*, *Nts*) are also markers of particular neuronal populations, so their differences may partly reflect neuronal composition rather than per-cell expression. The remaining 31 genes, including several *Abc*- and *Abhd*-family genes, shifted in the same direction across cell types, and heat-shock genes were also elevated in P70 males across cell types. This indicates a difference between the P70 male and female samples that cannot be separated from sex with two animals per group. Given the small number of animals, all P70 differences should be considered candidates for validation.

Comparisons within P14 and P28 showed differences across all cell types consistent with sample-level effects; at P14, sequencing depth was confounded with sex (Supp. Fig. 7D-E). These comparisons were therefore not interpreted as sex differences.

### *Spp1* as a marker for EN9 and IN4 neurons

Our scRNA-seq dataset provides a rich resource for finding marker genes that can be used to identify IC neuron clusters. To demonstrate this, we examined the differentially expressed genes for EN9 and IN4, two clusters that stood out for their high expression of ion channel genes associated with fast temporal processing (i.e., HCN, Kv1, Kv3, Nav1.2, and Nav1.6 channel genes; Fig. 3E and Supp. Fig. 4C). Interestingly, we found that EN9 and IN4 both highly expressed *Spp1*, the gene for osteopontin (Fig. 6A). Osteopontin (OPN) is a highly phosphorylated glycoprotein that promotes osteoblast adhesion (Butler 1989), regulates immune cell responses to injuries and diseases (Rittling and Singh 2015), and has recently been identified in neurons and glia (Li and Jakobs 2026, 2022). In glial cells, OPN serves as a sensor of damage or inflammation and as a signaling protein between neurons and microglia (Li and Jakobs 2026); (Yim et al. 2022). In neurons, *Spp1* has been identified as a marker of globular bushy cells in the cochlear nucleus (H. Liu et al. 2026) and OPN release by neurons promotes neuroprotection in the retina (Li and Jakobs 2026).

Because neuronal activity changes substantially throughout development, we tested whether *Spp1* expression changes across our developmental age points. We observed an increase in *Spp1* expression until P28, after which it stabilized (Fig. 6B-C). To confirm this change in *Spp1* expression, we performed fluorescent *in situ* hybridization (FISH) in IC tissue (Fig. 6D). We observed an increase in cells expressing *Spp1* through P28, consistent with the sequencing findings (Fig. 6D, left & 6E, Supp. Table 2). In addition, the proportion of *Spp1*-expressing cells that also expressed *Vgat* increased from 19% to 43% from P10 to P70 (Fig. 6F), suggesting that *Spp1* expression increases later in IN4 GABAergic neurons than in EN9 glutamatergic neurons. These results indicate that *Spp1* most reliably marks EN9 and IN4 at P28 or older.

**Figure 6.**
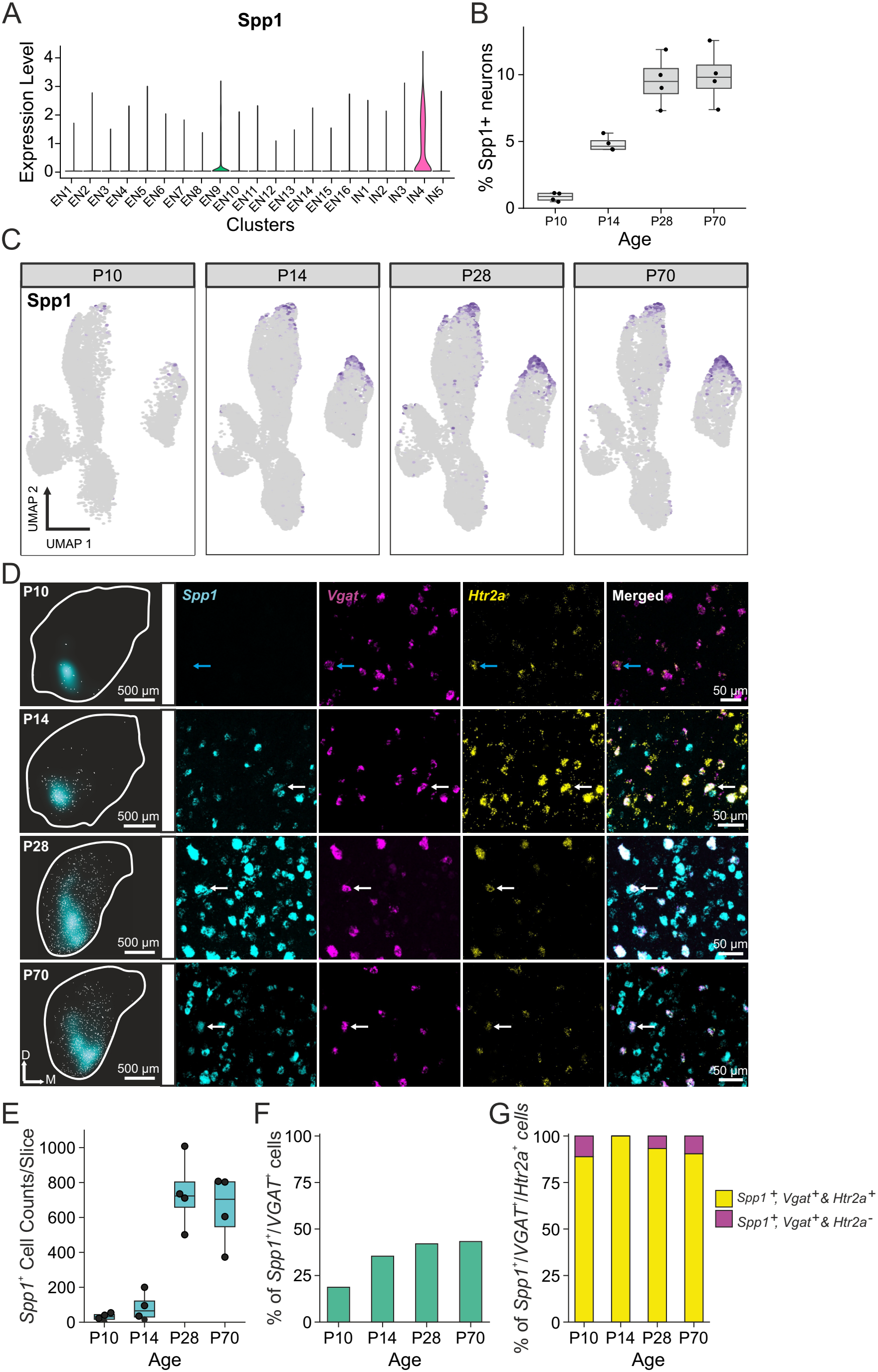
Spp1 neurons in the inferior colliculus. A) Violin plot showing the expression levels of *Spp1* in neuronal clusters. B) Box plot showing the proportion of *Spp1+* neurons compared to all other neurons. C) UMAP of neurons from all animals showing expression levels of *Spp1*, separated by age. Fluorescent in situ hybridization results confirm the scRNA-seq findings. D) *Spp1*-expressing cells were concentrated in the central nucleus of the IC and inhibitory *Spp1+* neurons also tended to express *Htr2a*, a marker for IN4 and IN5. The left column shows low-magnification images of one side of the IC, with *Spp1*-expressing cells labeled with a white marker and binned *Spp1*-expression levels indicated by a heatmap (cyan). The four right columns show higher-magnification images of labeling produced with probes against *Spp1* (cyan), *Slc32a1/Vgat* (magenta), and *Htr2a* (yellow), with merged images shown in the rightmost column. Blue arrows indicate a P10 cell that expressed *Vgat* and *Htr2a* but not *Spp1*. White arrows highlight examples of *Spp1+*/*Vgat+*/*Htr2a+* neurons. E) Fluorescent in situ hybridization confirmed that the number of *Spp1*-expressing cells increased across post-hearing development. Box-and-whisker plots show the median, the interquartile range, and 1.5x the interquartile range of the number of *Spp1+* neurons counted in each slice (counts are from 2 slices from 2 mice for each developmental age). F) Bar graph showing the percentage of *Vgat+* cells that were *Spp1+* summed across slices at each developmental age. G) At each age, most neurons that expressed *Spp1* and *Vgat* also expressed *Htr2a*.

Analysis of *Spp1*-labeling density in our FISH images indicated that *Spp1* expression was highest in the central nucleus of the IC (Fig. 6D, heatmap in left column), consistent with a role for *Spp1+* neurons in processing fast lemniscal input. To further confirm that *Spp1* and *Vgat* expression identify neurons in the IN4 cluster, we included probes in the FISH assay for *Htr2a*. *Htr2a* encodes the serotonin 2A receptor, which is expressed almost exclusively in GABAergic neurons (Galindo et al. 2026) and most strongly expressed in IN4 (Supp. Fig. 4H). We found that cells expressing *Vgat* and *Spp1* almost always expressed *Htr2a* (Fig. 6D and G). Thus, we propose that *Spp1* expression in combination with *Vgat* or *Vglut2* expression can be used to identify IN4 and EN9 neurons in P28 or older mice. These results support the use of our scRNA-seq dataset as a tool for better understanding the complex landscape of IC neuron types.

## Discussion

The IC is a midbrain hub of the central auditory pathway and a multisensory integration site that is important for many auditory computations, yet the cellular organization of the IC has been unresolved. Here we used single-cell RNA sequencing of 88,208 cells from the mouse IC at four ages spanning hearing onset (P10, P14, P28, and P70) to build a developmental atlas of IC cell types. Our findings demonstrate that IC neurons can be categorized into five excitatory and one inhibitory class, which can be further divided into 16 excitatory and 5 inhibitory clusters. Three main conclusions emerge.

First, several molecular markers used to define neuron types elsewhere in the brain translate poorly to the IC. Canonical cortical interneuron markers, including *Vip*, *Cck*, *Lamp5*, *Sncg*, *Tac1*, *Calb1* and, predominantly, *Sst*, labeled glutamatergic IC neurons, whereas *Pvalb*, *Nos1*, and *Calb2* were expressed by both excitatory and inhibitory clusters. Likewise, intrinsic physiology and dendritic morphology did not separate two IC neuron types that differ in neurotransmitter identity (NPY and VIP neurons), underscoring the value of a transcriptomic framework for classifying IC neurons.

Second, the IC contains a structured set of neuron types. Glutamatergic clusters grouped into five classes (Exc-I to Exc-V) with distinct transcription factor codes, ion channel repertoires, and neuromodulatory receptor profiles. The five GABAergic clusters shared transcription factors that define the midbrain GABAergic lineage, suggesting a common developmental origin, and formed a continuum whose two ends resemble the small and large GABAergic neuron types described anatomically. Individual neuron clusters can be identified by combinations of differentially expressed genes. To demonstrate this, we showed that *Spp1* can be used in combination with *Vgat* expression to identify an inhibitory neuron cluster, IN4.

Third, the period before hearing onset is transcriptionally distinct from all later ages. P10 differed most from the other ages in cluster composition, and in gene expression in neurons, astrocytes and microglia; P14 reflected large changes in gene expression that were likely driven by hearing onset; developmental changes largely stabilized by P28, with comparatively few changes emerging at P70. The transcriptome of IC neurons therefore approaches its adult state by the end of the first postnatal month. In contrast, sex had only minor effects on cell composition and gene expression, with most differences only evident at the P70 time point.

## Implications

Our dataset complements recent transcriptomic studies of the IC (M. Liu et al. 2026; Jie Cao et al. 2026; Jankovic et al. 2026) and maps onto the IC types defined in the ABC atlas (Yao et al. 2023), thereby enabling clusters to be compared across studies. Our study’s main additions include examination of developmental stages spanning hearing onset, sample sizes that support the identification of new neuron clusters and their hierarchical relationships, comparison of results from both sexes, examination of glial populations, and validation of key findings by in situ hybridization.

One implication of our study concerns the genetic tools used to access IC neurons. Many Cre-driver mouse lines were developed to target cortical interneurons, and it is tempting to assume they also label inhibitory neurons in other brain regions too. Our data show that this assumption does not hold in the IC. VIP and CCK neurons were glutamatergic, as previously reported (Goyer et al. 2019; Kreeger et al. 2021), as were about 85% of *Sst* neurons (see also (M. Liu et al. 2024; Tomioka et al. 2026; M. Liu et al. 2026), and *Lamp5*, *Sncg*, *Tac1* and *Calb1* were restricted to excitatory clusters. *Pvalb* was expressed by both glutamatergic and GABAergic classes (as in (M. Liu et al. 2024), and its expression increased after P10. Studies using these lines in the IC should therefore confirm the neurotransmitter identity of the labeled cells, and bear in mind that the composition of the labeled population may change with age. Conversely, the field has lacked a somatic marker for glutamatergic IC neurons, because VGLUT2 protein is concentrated in axon terminals (Altschuler et al. 2008). Our study identified *Cacna2d1*, *Lhx9*, and *Nrn1* as potential candidate markers for labeling or targeting IC glutamatergic neurons.

A second implication concerns how IC neuron types are defined. Commonly measured intrinsic and morphological features, alone or in combination, failed to reliably distinguish NPY and VIP neurons. This does not make such features uninformative, but it suggests that classifications based on them alone will tend to merge distinct types. The transcriptomic classes described here provide a reference against which physiological and anatomical features can now be assessed, ideally in the same cells.

Third, channel and receptor profiles generate testable predictions about function. Clusters EN5, EN6, EN9, EN14 and IN4 co-expressed HCN1, Kv1 and Kv3 genes, a combination that supports fast membrane properties in auditory brainstem neurons (Cao and Oertel 2011; Golding and Oertel 2012; Kaczmarek and Zhang 2017), and are candidates for temporally precise processing in the IC. Some of these fast neurons also expressed *Kcnq4* or *Kcnq5* (Wang and Li 2016), suggesting that neuromodulators could adjust their excitability. *Gria3*/*Gria4*-rich, *Gria2*-poor AMPA receptor profiles in IN4 and IN5 point to rapid feedforward inhibition, whereas broad *Grin2d* expression indicates that the slow, Mg²⁺-resistant NMDA currents we described previously (Drotos et al. 2025) are a feature of many IC neuron types. Inhibitory and modulatory receptors were also cluster-specific. *Gabra4* and *Gabra5* suggest tonic GABAergic inhibition in a subset of excitatory clusters (Braat and Kooy 2015). *Glra1* was highest in fast-spiking clusters, consistent with glycinergic lemniscal input, while *Glra3*, which is required for normal auditory brainstem responses (Dlugaiczyk et al. 2016), was enriched in a complementary set. EN2 combined *Drd2, Ppp1r1b* and *Chrm1*, making it a likely target of both cholinergic input and the dopaminergic input from the subparafascicular thalamic nucleus (Hoyt et al. 2019). *Htr2a* and *Grm3* were largely confined to inhibitory clusters. Thus cholinergic, dopaminergic, serotonergic and metabotropic glutamatergic signals likely act on distinct IC neuron types rather than on the IC as a whole.

Several disease-linked genes also showed restricted expression. Because audiogenic seizures usually originate in the IC (Faingold 2002), *Scn8a* enrichment in IN3–IN5 leads us to hypothesize that SCN8A-associated audiogenic seizures (Wengert et al. 2021) involve reduced excitability of IC inhibitory neurons. Likewise, *Kcnq4* expression in EN9 and EN14 suggests a possible central contribution to DFNA2 hearing loss (Kubisch et al. 1999). Because transcript levels do not always predict functional channel density, these predictions will need to be tested electrophysiologically.

### Identifying neural circuits

A central aim of IC research is to link neuron types to circuits, and the class structure described here allows several such links to be proposed. Within Exc-I, EN9 and possibly EN5 combined fast-spiking genes, neurofilament genes and *Glra1*, suggesting large principal neurons of the central nucleus that receive glycinergic lemniscal input (Choy Buentello et al. 2015). IN4 showed the clearest correspondence to an anatomically defined type. Its fast-spiking profile, *Nefh* and *Spp1* expression, and expression of the perineuronal net component *Hapln1* match those of large GABAergic neurons that have perineuronal nets, have somata ringed by VGLUT2 terminals and project to the medial geniculate body (Ito et al. 2009; Beebe et al. 2016). Our *Spp1*/*Vgat*/*Htr2a* FISH data show that this population can be identified with a small set of markers, and that *Spp1* expression in these cells rises sharply after hearing onset. Together, EN9 and IN4 define a candidate fast lemniscal pathway of parallel excitatory and inhibitory projections to the auditory thalamus, a motif predicted from anatomy (Ito et al. 2009; Beebe et al. 2016) that can now be targeted genetically.

Other neuron classes point to circuits beyond the lemniscal core. Exc-II neurons were rich in neuropeptides (*Sst*, *Penk*, *Tac1*, *Pdyn*) and neuromodulatory signaling components (*Ppp1r1b*, *Cnr1*), and *Sst*+ neurons were enriched in the IC cortices in our HCR data. Because *Sst*+ IC neurons project to the auditory thalamus (Liu et al. 2026), Exc-II may represent a peptidergic tectothalamic output from the IC shell. Exc-IV expressed receptors for relaxin-3, neuropeptide FF, CRH, tachykinins, opioids, and orexin, suggesting a population through which arousal and stress systems could tune auditory processing. Exc-V expressed a dorsal-midbrain transcription factor code (*Pou4f1*–*3*, *Barhl2*, *Ebf1*–*3*) shared with the superior colliculus and periaqueductal gray, and a subset of our neurons mapped to SC and PAG types in the ABC Atlas. Since the IC projects to both structures in support of defensive behaviors (Xiong et al. 2015; Chen et al. 2018), Exc-V is a candidate substrate for these outputs and for multisensory integration in the IC shell. Exc-V was also the most stable class across ages, arguing that it is a distinct lineage rather than an immature state.

The dataset also provides new insights into the VIP and NPY neurons that were previously identified by our group. *Vip* was almost exclusively expressed in EN15, suggesting that this cluster corresponds to the excitatory stellate neurons we identified as expressing *Vip* and being labeled with tdTomato expression in VIP-Cre::Ai14 mice (Beebe et al. 2022; Goyer et al. 2019). EN15 also expressed the nicotinic subunits *Chrna3* and *Chrnb4*, consistent with our pharmacological study showing that VIP neurons exhibit long-lasting cholinergic currents mediated by α3β4* nicotinic acetylcholine receptors (Rivera-Perez et al. 2021). An interesting new finding here is that EN15 also expressed *Grp*. In the arcuate nucleus of the hypothalamus, GRP excites NPY neurons, suggesting that in the IC, VIP neurons might similarly excite NPY neurons through GRP release (van den Pol et al. 2009).

*Npy* was expressed in four of five GABAergic clusters, so the population previously treated as a single class of NPY stellate neurons (Silveira et al. 2020) likely spans several transcriptomic types. Earlier studies showed that IC GABAergic neurons exhibit at least two firing patterns and include neurons with disc-shaped and stellate morphologies (Ono et al., 2005; Oliver et al., 1994), but in our previous studies examining NPY neurons labeled in NPY-hrGFP mice and NPY-FlpO::Ai65F mice we found that fluorescently labeled neurons exhibited stellate morphology and sustained firing patterns (Silveira et al., 2020; Silveira et al., 2024). The homogeneity of NPY neurons in NPY-hrGFP and NPY-FlpO::Ai65F mice raises the possibility that these mouse lines label a subset of the neuron clusters identified here as expressing *Npy*. Determining how transgenic mouse lines map to transcriptomic clusters is an important direction for future studies. We also previously showed that ∼80% of glutamatergic IC neurons express the NPY receptor, *Npy1r*, and that activation of Y_1_R receptors inhibits these neurons and reduces recurrent excitation (Silveira et al. 2023). Here, we found that *Npy1r* expression was concentrated in Exc-I, suggesting that these neurons are the main targets in the IC for modulation by NPY signaling. Furthermore, we found that monoamine receptors were distributed across distinct GABAergic types (*Adra1a* in IN1, *Htr2c* in IN2, *Htr2a* in IN4 and IN5), predicting that noradrenergic and serotonergic inputs act on different arms of IC inhibition. These results need to be validated in future studies by combining cluster markers with spatial, connectivity and physiological measurements.

### Glia

Although our main focus was on neurons, the dataset also describes how IC glia develop across hearing onset. The three main glial populations matured on different timelines. Microglia changed most between P10 and P14, after which homeostatic genes such as *P2ry12* and *Csf1r* were established, consistent with microglial maturation by the second postnatal week (Bennett et al. 2016). Astrocytes changed most before P28 and little thereafter (Bushong et al. 2004), whereas oligodendrocyte-lineage cells changed steadily across all ages, in line with ongoing oligodendrogenesis and myelination (Ffrench-Constant and Raff 1986; Ozarkar et al. 2025). Glial maturation in the IC thus brackets hearing onset: microglia mature around it, astrocytes over the following two weeks, and oligodendrocytes well beyond it.

Some features of IC astrocytes differed from those described in the forebrain. *Grm3* was highest at P10 and declined thereafter, whereas *Grm3* expression in cortical and hippocampal astrocytes persists into adulthood (Sun et al. 2013). Together with our previous finding that IC and SC astrocytes differ in their mGluR repertoire (Kellner et al. 2026), this suggests that the way IC astrocytes sense neuronal glutamate changes during development and may differ from forebrain astrocytes. The transient enrichment of *Slc1a2*, *Sparcl1* and *Cst3* at P14 further points to a phase of synapse-related astrocyte activity that coincides with the onset of hearing. Given the high firing rates and temporal precision of many auditory neurons, IC astrocytes may carry region-specific specializations for glutamate clearance and ion buffering. Comparing them with astrocytes from other regions (Batiuk et al. 2020), and resolving oligodendrocyte subtypes (Heo et al. 2025), are important next steps.

### Developmental changes and sex differences

The developmental results support our hypothesis that IC cell populations change substantially around the onset of hearing. The largest differences, in both cluster composition and gene expression, separated P10 from all later ages; P14 remained distinct, and P28 and P70 were similar. The sequence of enriched gene sets, from synapse and cell-projection organization at P10 to oxidative phosphorylation at P14, myelin-related terms at P28, and postsynaptic and transport terms at P70, suggests that circuit assembly is followed by a rise in metabolic demand as sound-driven activity begins, and then by myelination and synaptic refinement. Individual markers followed this time course: *Pvalb* was low at P10 and reached adult levels by P14, *Sst* declined over development, and *Spp1*+ neurons increased until P28 in both sequencing and FISH data. The rise of *Pvalb* and *Spp1* in fast-spiking clusters after hearing onset is consistent with activity-dependent maturation, although our design cannot test this directly.

Importantly, the main transcriptional families (Exc-I, Exc-III, Exc-V and the EN10–EN12 core) were already present at P10, whereas their relationships changed with age. This suggests that IC cell types are specified before hearing onset, and that sensory onset and later development tune their properties rather than create new types. Changes in cluster proportions after P10 should be read in this light: they may reflect shifts in gene expression that move cells between neighboring clusters, rather than the addition or loss of cells.

Two caveats apply. First, hearing onset coincides with eye opening and other developmental events, so the P10–P14 transition cannot be attributed specifically to auditory experience; experiments using models of conductive hearing loss or deafness would be needed to isolate the contribution of sound-driven activity. Second, P10 cells had fewer UMIs and detected genes than cells from other ages, which may contribute to the larger number of differentially expressed genes at this age.

With two males and two females per age, our power to detect sex differences was limited, and when comparing within a single age, we could not fully separate sex from differences between individual samples. Within these limits, sex did not affect the ratio of excitatory to inhibitory neurons, and in neurons, no autosomal gene differed between the sexes when combining all ages. Sex differences were more evident in glia: astrocytes showed a modest but consistent female bias in genes involved in the endoplasmic reticulum and secretory pathway, including *Mfge8*, a gene implicated in astrocyte–microglia communication (Sokolova et al. 2026). This bias was present from P10 onwards and was shared by OLs and microglia, suggesting that glial sex differences in the IC are established before puberty.

In adult neurons (P70), we identified candidate sex differences in genes related to neuronal excitability (*Kcnip4*), inhibitory signaling (*Gabrr2*), neuroprotection (*Ngb*) and androgen signaling (*Ar*). However, they rest on two animals per sex, and part of these differences was shared across all cell types, indicating effects at the level of individual samples. These genes should therefore be treated as hypotheses for future validation.

### Future directions

Our results open several directions for future studies. The most pressing is to place transcriptomic types in space and in circuits. Because we dissected the whole IC, we cannot yet assign clusters to the central nucleus, the dorsal and lateral cortices, or neighboring structures. Spatial transcriptomics or multiplexed in situ hybridization with cluster markers would test our predictions that EN9 and IN4 are enriched in the central nucleus and Exc-II and Exc-V in the IC shell.

Markers identified here, such as *Spp1* and *Htr2a* for IN4, *Crhbp* for IN4 and IN5, and *Lhx9* or *Cacna2d1* for excitatory neurons, could form the basis of intersectional genetic strategies for targeting individual types, as has been achieved in the superior colliculus (Chen et al. 2025). Developmentally, adding earlier ages and manipulations of auditory input would distinguish genetically programmed from experience-dependent maturation, and adding aged animals would allow the dataset to address age-related hearing loss, for which the *Cdh23*-corrected mouse line used here is well suited. Finally, the cluster-specific enrichment of disease-linked genes such as *Scn8a*, *Kcnq4* and *Scn2a* provides a starting point for studying how the IC contributes to audiogenic seizures, hereditary hearing loss and auditory features of autism. To support these efforts, the annotated dataset is publicly available through GEO and the CZ CELLxGENE Discover platform.

## Methods

### Lead contact

Requests for sharing resources and reagents should be directed to the Lead Contact, Vered Kellner

### Materials availability

No materials were generated in this study.

### Data availability

All raw and preprocessed sequencing data generated for this study, as well as the processed Seurat object, have been deposited in NCBI Gene Expression Omnibus (GEO). To promote open access to data, we deposited the annotated dataset onto the Chan Zuckerberg CELL by GENE Discover Platform (Link). Source data are provided with this paper. Any other data reported in this paper are available from the lead contact upon reasonable request.

### Code availability

All code generated for this study was deposited on GitHub (link).

### Experimental model

#### Animals

All animal experimental procedures were performed in compliance with protocols approved by the Institutional Animal Care and Use Committee (IACUC) at the University of Michigan and by the Federal Ministry of Women, Science and Research in Austria. B6.CAST-*Cdh23*^Ahl+^/Kjn mice (Jackson Laboratory, stock #002756) of both sexes were used at the following ages P10, P14, P28, and P70 (4 animals per group - 2 male, 2 female) for scRNA-seq. For fluorescent *in situ* hybridization, B6.CAST-*Cdh23*^Ahl+^/Kjn mice aged P10, P14, P28, and P70 (2 animals per group - 1 male, 1 female) were used. Excess mice from other projects, maintained on a mixed C57BL6 and FVB background, were used in the Kellner lab for fluorescent *in situ* hybridization at ages corresponding to the mice used for scRNAseq. Mice were maintained on a 12-h light/dark cycle with food and water provided *ad libitum*.

### Methods details

#### Single cell isolation

IC samples were collected from mice aged P10, P14, P28, and P70, with samples collected from 2 male and 2 female mice per age. Each mouse was anesthetized with isoflurane and perfused with chilled PBS (Fisher Scientific, cat. no. 21-040-CV) for 1 minute, then with 4% paraformaldehyde (Fisher Scientific, cat. no. NC0528893) diluted in PBS for 8 minutes. The brain was then extracted from the skull, and the IC was separated from surrounding brain regions under a dissection microscope. The tissue was then processed and fixed according to the 10x Genomics Protocol #CG000553 using the Chromium Next GEM Single Cell Fixed RNA Sample Preparation Kit (cat# 1000414). Briefly, tissue was weighed and minced in a pre-chilled glass dish. Tissue was then agitated with a fixation buffer (1 mL/25 mg of tissue) and incubated for 24 hours at 4°C. The sample was then centrifuged, and the supernatant was removed. The tissue was then stored in a mixture of 10% glycerol and 10% enhancer, diluted in quenching buffer and stored at -80°C until all samples were collected. Because the 10x Genomics FLEX assay works with fixed and frozen tissue, we were able to accumulate IC samples over 3 months and then submit them together for a single sequencing run.

#### RNA sequencing

Library prep and next-generation sequencing was carried out in the Advanced Genomics Core at the University of Michigan. Tissue was dissociated using the Miltenyi OctoMACS following the 10x Genomics Protocol #CG000553, and cells were counted on Luna Fx7 (Logos Biosystems). Samples were pooled and processed according to the manufacturer’s instructions for the 10x Genomics Chromium Fixed RNA Profiling Reagent Kits for Multiplexed Samples (PN 1000568). Library prep was carried out using the Chromium Mouse Transcriptome Probe Set v1.0.1, and the library was subjected to pair-end sequencing on an Illumina NovaSeq 6000. Final library quality was assessed using the LabChip GXII HT (PerkinElmer), and libraries were quantified by Qubit (ThermoFisher). BCL Convert Software v4.0 (Illumina) was used to generate de-multiplexed Fastq files. 8,000 cells were targeted, and the mean reads per cell were ∼20 - 25k. Cellranger-8.0.1 was used to align the data to the Mus_musculus-GRCm38-mm10-2020-A transcriptome.

#### Preprocessing and quality control

The raw feature matrix for each individual sample was initially preprocessed with the SoupX algorithm (Young and Behjati 2020) in RStudio. By plotting the myelin basic protein (*Mbp*) gene, which should be restricted to mature oligodendrocytes, we determined that ambient RNA persisted. Therefore, we additionally applied Decontx (Yang et al. 2020) with delta values of 10 and 20. We then combined all samples and created a Seurat object (Seurat V5; Hao et al. 2024). We then followed a standard Seurat workflow and quality control (feature counts were >200 and <10k; PCs=40; mitochondrial genes < 5%). Parts of the code were inspired by Choi et al. 2023.

#### Integrated identification of cell types

The FindNeighbors (k.param =20) and FindClusters algorithm in combination with the Uniform Manifold Approximation and Projection (UMAP) algorithm was used for initial clustering and two-dimensional data reduction (Blondel et al. 2008; Becht et al. 2018). The data were integrated across ages using CCA (see Supp. Fig. 1A). To identify cell types, we used the FindAllMarkers algorithm (LogFC > 0.25, positive only). We then manually compared the top 10 - 20 genes for each cluster to the Allen Institute mouse whole cortex and hippocampus dataset (Yao et al. 2021) and, in some cases, also to the Greenberg lab database (Hrvatin et al. 2018). If clusters showed ambiguous genes arising from multiple cell types, we removed these clusters and reprocessed the data. We then extracted each cell type and performed preprocessing and clustering as described above. Ambiguous clusters were removed. We then merged all cell types into a single object and reintegrated the data.

#### Processing of neurons

As we were interested in creating a taxonomic atlas of neurons in the IC, we isolated the neuronal clusters and ensured they were free of contamination by ambient RNA. To this end, we first calculated cellular z-scores for specific oligodendrocyte and vascular genes and set a threshold of 2.5. If neuronal cells expressed these genes in quantities exceeding this threshold, we removed them. We then converted the Seurat object into a cell_data_set object in Monocle 3 (Cao et al., 2019) and used the graph_test algorithm, which implements Moran’s I statistics to identify patterns of expression in a two-dimensional reduced expression data. We found strongly expressed modules in specific clusters that corresponded to non-neuronal contamination, and so we removed these clusters. Once we were satisfied that our data was largely free of ambient RNA, we converted it back into a Seurat object and merged all cell types again to reach the final object. To continue with the neuronal cluster, we extracted the neurons and used the Clustree algorithm (Zappia and Oshlack, 2018; Supp. Fig. 3A-B) to choose our resolution (0.8; PC=30). We identified inhibitory cell types based solely on their expression of *Gad1*, *Gad2*, and *Slc32a1 (Vgat)*. All other clusters were considered excitatory. We classified each neuronal cluster based on both the top marker genes and the DEGs identified using the FindAllMarkers algorithm. To determine differential gene expression across ages, we processed the excitatory and inhibitory clusters separately, as well as astrocytes, oligo-lineage cells and microglia. We first filtered the cells that had a mean gene expression above 0.1 and an enrichment in the gene compared to other cell types (mean expression cell type-mean expression all cells > 0). We then used the FindAllMarkers across ages using the MAST option and Fold change>0.25. To find a marker of excitatory neurons we used FindMarkers on the excitatory vs. the inhibitory neuron populations with a min.pct of 0.5 and a Log2FC threshold of 0.5. We then constrained pct.1>0.7 and pct.2<0.3 to find the enriched excitatory genes.

For Monocle 3 analysis of neurons, we rounded the raw counts and converted the neuronal clusters into a cell_data_set. We then preprocessed the data using 25 dimensions and aligned the ages using align_cds (Haghverdi et al. 2018). We clustered the data using Leiden community detection with resolution 0.001, k=55, a fixed random seed (10001) and 10 iterations.

#### Sex differences in gene expression

Sex differences were analyzed separately for neurons, astrocytes, OLs, microglia and all cells combined, using the same pipeline. Ambient-RNA-corrected counts (SoupX) of all cells of a given type were summed per animal (Seurat *AggregateExpression*) and rounded to integers. Genes were filtered with *filterByExpr* and TMM-normalised, and models were fitted with *glmQLFit* (robust = TRUE) and tested with quasi-likelihood F-tests (edgeR). For the pooled analysis across ages, we fitted ∼ age + sex (8 males vs 8 females). For age-specific analyses, we fitted a model with one group per sex × age combination, tested male–female contrasts within each age, and estimated dispersion from all 16 animals. The comparison at P70 was specified in advance. Age dependence was tested with the contrast (male − female at P70) − mean(male − female at P10 and P28); genes were called adult-specific if this contrast had P < 0.05 in the same direction as the P70 difference. P14 was excluded from this baseline because sequencing depth was confounded with sex at that age.

Sex labels were confirmed for all animals using Y-linked genes. For autosomal analyses, Y-linked genes (org.Mm.eg.db annotation) and known X-inactivation escape and pseudoautosomal genes (*Xist*, *Tsix*, *Jpx*, *Ftx*, *Kdm6a*, *Kdm5c*, *Eif2s3x*, *Ddx3x*, *Mid1*, *Erdr1*) were removed before Benjamini–Hochberg correction. For multidimensional scaling of whole-tissue pseudobulk samples (limma *plotMDS*, leading log-fold-change distances), all genes on chromosomes X and Y were removed. Two P70 male samples contained transcripts typical of lacrimal and salivary glands (*Scgb1b* and *Scgb2b* families, *Mucl2*, *Prol1*, *Pip*, *Car6*). Cells with ≥3 UMIs from these genes were removed before pseudobulk aggregation (37 cells, all neurons), and the genes were excluded from all tests.

Candidate sex differences at P70 were required to reach FDR < 0.10, with no overlap between the values of the two males and the two females. They also had to keep the same direction with P < 0.05 in six sensitivity analyses: adjustment for per-animal median genes detected per cell; adjustment for per-animal cell number; voom with sample quality weights (limma); binomial downsampling of all animals to equal median UMIs per cell (scuttle); and omission of each P70 male in turn.

To exclude contamination, we calculated per-animal marker scores (mean log-CPM) for every lineage other than the one analyzed: neurons (*Snap25*, *Syt1*, *Stmn2*), astrocytes (*Aqp4*, *Gfap*, *Slc1a2*), oligodendrocytes (*Mbp*, *Plp1*, *Mog*), microglia (*P2ry12*, *Tmem119*, *Hexb*) and vascular cells (*Cldn5*, *Pecam1*, *Pdgfrb*). Candidates were excluded if their deviations from the sex × age group means, correlated across the 16 animals, exceeded |r| = 0.7 for any marker score. To distinguish cell-type-specific from sample-level differences, we tested whether genes differing between the sexes in one cell type also differed in the same direction in other cell types from the same animals, compared with 1,000 randomly selected genes. Neuronal P70 candidates were classified as neuron-specific if they did not differ in the same direction (P < 0.05) in astrocytes or oligodendrocyte-lineage cells. Gene set testing used camera (limma) with GO Biological Process sets from MSigDB (C5, via msigdbr with human-to-mouse ortholog mapping; 15–500 genes), with sex-chromosome and exocrine genes excluded.

#### Analysis of electrophysiological and morphological features of NPY and VIP IC neurons

Electrophysiological recordings and morphological reconstructions were originally collected in (Silveira et al. 2020, 2024) for NPY neurons and (Goyer et al. 2019) for VIP neurons. Methods for whole-cell patch-clamp electrophysiological recordings and morphological reconstructions can be found in the respective papers. In brief, IC slices from NPY-hrGFP, NPY-IRES2-FlpO::Ai65f or VIP-IRES-Cre::Ai14 mice were collected in artificial cerebrospinal fluid (aCSF) at 34°C and physiological pH. IC slices were constantly perfused, and recordings were targeted to fluorescently tagged NPY and VIP neurons. Whole-cell patch-clamp recordings captured intrinsic properties of individual neurons, including resting membrane potential (RMP), membrane time constant, input resistance at peak and steady states, rheobase, voltage-sag ratios for current steps that drove the membrane potential to -91 mV and -111 mV, and spike frequency adaptation (SFA) for current steps that elicited 5 and 10 spikes. In addition, recording pipettes were filled with an internal solution containing biocytin, enabling recovery of recorded neurons. Post hoc staining of IC slices with fluorescently tagged streptavidin was conducted, and slices were imaged on a scanning confocal microscope. 3D reconstructions of somas and dendrites were performed with Neurolucida 360 software (MBF Bioscience). Morphometric properties, including total length, number of nodes, number of terminal tips, maximum branch order, mean branch length, maximum branch length, mean tortuosity, convex hull volume, convex hull surface area, length PCA, width PCA, depth PCA, length-width PCA ratio, length-depth PCA ratio, flatness, dendrite volume, and sphericity, were quantified using the NeuroM library (Arnaudon et al. 2024).

To determine whether the electrophysiological properties and morphological features of NPY and VIP IC neurons were sufficient to differentiate between these IC neuron types, we first curated each dataset to remove highly correlated features that could skew clustering results. To do this, we prepared correlation matrices, and for pairs of features that exhibited Pearson’s *r* values ≥ 0.60, one feature was maintained and the other discarded.. This process was repeated until we identified six electrophysiological and six morphological features that exhibited <0.60 Pearson’s *r* correlations with each other as key features for clustering analysis. We then applied z-score standardization and unsupervised clustering approaches to the de-identified data. We applied a Gaussian mixture model (GMM) and K-means unsupervised clustering approach using the Scikit-learn library (Pedregosa et al. 2012) on each dataset and visualized the results on a dimensionality-reduced principal component analysis (PCA) plot. Adjusted Rand Index (ARI) was computed for all plots to assess the accuracy of the alignment between the GMM or K-means clusters to the ground-truth data representing the identity of individual neurons. Similarly, for neurons with recorded physiological properties and matching morphological properties, we conducted the same correlation and clustering analyses.

#### Fluorescent *in situ* hybridization

HCR: 7 female and 10 male mice at P10, P14, P28 and P70 (see Supp. Table 2) were deeply anesthetized with an intraperitoneal injection of Ketamine (100 mg/kg) and Xylazine (40 mg/kg) and perfused transcardially with 10-20 ml of 0.1 M phosphate-buffered saline (1× PBS) and then 10-20 ml of freshly prepared, cold 4% paraformaldehyde (PFA; Formaldehyde 37-38% w/w stabilized with methanol (Reag. USP) for analysis, ACS (Applichem, 141328.1211), diluted 1:10 in PBS) in 1× PBS (pH 7.4). The brains were removed and postfixed in 4% PFA/PBS at 4 °C overnight and then cryoprotected in 30% sucrose/0.1% sodium azide in 1× PBS at 4 °C for at least 24 h. The brains were then embedded in Epredia Cryomatrix embedding resin (Fisher Scientific, 6769006) and frozen using liquid nitrogen. Tissue samples were sectioned sagittally at −20 °C using a Leica CM1950 cryostat at a thickness of 25 μm. These slides were placed at −20 °C overnight, then stored at −80 °C. Hybridization chain reaction (HCR) immunofluorescence and RNA-FISH were performed using the manufacturer’s protocol (Molecular Instruments).

Probes targeting *Pvalb*, *SST*, *VGluT2* and *Gad2* were designed and purchased through Molecular Instruments. These probes were all amplified using hairpin amplifiers (Molecular Instruments). Following the HCR RNA-FISH protocol, lipofuscin was quenched using TrueBlack Plus (1:40 in 1× PBS, Biotium, 23014) for 10 min, washed twice by immersing slides in 1× PBS for 5 min, and stained with 4’,6-diamidino-2-phenylindole (DAPI; 1:5,000 in 1× PBS, Invitrogen H3570) for 5 min. Images were acquired using a Zeiss LSM 980 confocal microscope at the Medical University of Vienna Imaging Core.

RNAscope: 1 male and 1 female B6.CAST-*Cdh23*^Ahl+^/*Kjn* mouse at each of four ages, P10, P14, P28, and P70, were deeply anesthetized with isoflurane. Brains were quickly extracted and placed in methyl butane (Fisher Scientific, cat. no. AA19387AP), which was cooled on dry ice for 1 hour before use, for 10 seconds, rendering the brain completely frozen. Tissue samples were then stored at -80°C for at least 24 hours, then acclimated to -20°C for 1 hour, and sectioned coronally using a Leica CM 1950 cryostat at a thickness of 15 μm, and mounted on Superfrost Plus slides (Fisher Scientific, cat. no. 22037246). Slides were then labeled using the RNAscope Multiplex Fluorescent V2 Assay 4-plex kit (ACDBio cat. no. 323120). In short, tissue was fixed in 10% neutral-buffered formalin (Millipore Sigma cat. no. HT501128) for 1 hour and dehydrated through a series of ethanol concentrations. A hydrophobic barrier was drawn on the slide surrounding the tissue (Fisher Scientific, cat. no. NC9545623), and hydrogen peroxide and protease solution were incubated on the sample. To characterize the target mRNA of IC neurons, the following probes were used: *Htr2a*-C1 (ACDBio, cat. no. 401291), *Spp1*-C3 (ACDBio, cat. no. 435191), and *Slc32a1*-C4 (ACDBio, cat. no. 319191). Control slides were used containing positive and negative probes (ACDBio cat. no. 321831 & 321811). All probes were incubated on samples for 2 hours at 40°C in a humidified chamber. Amplification of probes was conducted, and opal dyes were assigned to each channel: Opal 520 (Akoya Biosciences, cat. no. FP1487001KT), Opal 570 (Akoya Biosciences, cat. no. FP1488001KT), and Opal 690 (Akoya Biosciences, cat. no. FP1497001KT). Tissue was counterstained for DAPI and coverslipped using ProLong Gold Antifade Mountant (Fisher Scientific, cat. no. P36930). Images were acquired using a Zeiss LSM 980 confocal microscope at the University of Michigan Imaging Core.

#### Image analysis of RNA FISH

Image analysis was performed in HALO (v3.6.4134, Indica Labs) to count *Pvalb*- and *Sst*-expressing cells and determine how many of them co-expressed *Vglut2* or *Gad2*. The IC was manually selected as the region of interest and analyzed with the Object Colocalization FL algorithm (v2.1.4, Indica Labs). This tool allows the local contrast threshold, minimum intensity threshold and object size limits (µm²) to be set for each channel. These parameters were adjusted to detect each individual cell expressing the target mRNAs. The output included cell counts for *Pvalb*⁺ (or *Sst*⁺), *Vglut2*⁺ and *Gad2*⁺ cells, as well as the number of double-positive cells. The results were exported, and figures were generated in R using ggplot2.

For *Htr2a*, *Spp1*, and *Slc32a1* images, stitching was performed in Zeiss Zen lite software, then transferred to QuPath Version 0.7.0 (Bankhead et al. 2017) for manual counting, with identifying markers placed above each cell expressing the mRNA of interest. Density maps of *Spp1*+ counts were generated using a Gaussian-weighted approach and bilinear smoothing. Quantification graphs were generated in Python 3.13.7 with the following libraries: pandas, matplotlib, and seaborn.

## Description of Supplementary materials

Supplementary Figures 1-7.

Supplementary Table 1: Top 100 genes expressed, differentially expressed genes and Monocle 3 cluster genes for neuronal clusters.

Supplementary Table 2: Counts for *in situ* hybridization results for PV/SST and for Spp1 cells.

Supplementary Table 3: Classification of neurons into classes

Supplementary Table 4: Top 100 differentially expressed genes over ages for excitatory and inhibitory neurons.

Supplementary Table 5: Top 10 GSEA terms for neurons per age.

Supplementary Table 6: Top 100 differentially expressed genes over ages for oligo-lineage cells, astrocytes and microglia.

Supplementary Table 7: Top GSEA terms for oligo-lineage cells, astrocytes and microglia per age.

Supplementary Table 8: Pseudobulk sex difference results for the different cell types and whole object.

## Acknowledgements

We thank Barbara Czuczu from the Medical University of Vienna for analysis help. This work was supported in part by National Institute of Health grants R01 DC018284 (MTR) and F31 DC023101 (EDMH). Additional support was provided by the BRCF Advanced Genomics Core at the University of Michigan, the University of Michigan Single Cell Spatial Analysis Program, and National Institute of Health grant P30 CA046592 by the use of the following Cancer Center Shared Resource: Single Cell and Spatial Analysis Shared Resource.

## Author contributions

Project conception - V.K. & M.T.R.; Project design - V.K., M.T.R., E.D.M.H.; formal analysis - V.K., E.B., E.D.M.H.; sample collection - E.B. & E.D.M.H.; funding acquisition - M.T.R. & E.D.M.H; writing manuscript - all authors.

## AI use

Perplexity, Perplexity Pro, and Claude were used for parts of the code generation and troubleshooting, conceptual classifications into cell types and super-classes and initial draft of the discussion. The authors take full responsibility for the data, text, and conclusions provided in this paper.

