## Supplemental Figures for "Molecular diversity and maturation of inferior colliculus neurons across hearing onset"

### Supplemental Figure 1 (related to Figure 1)

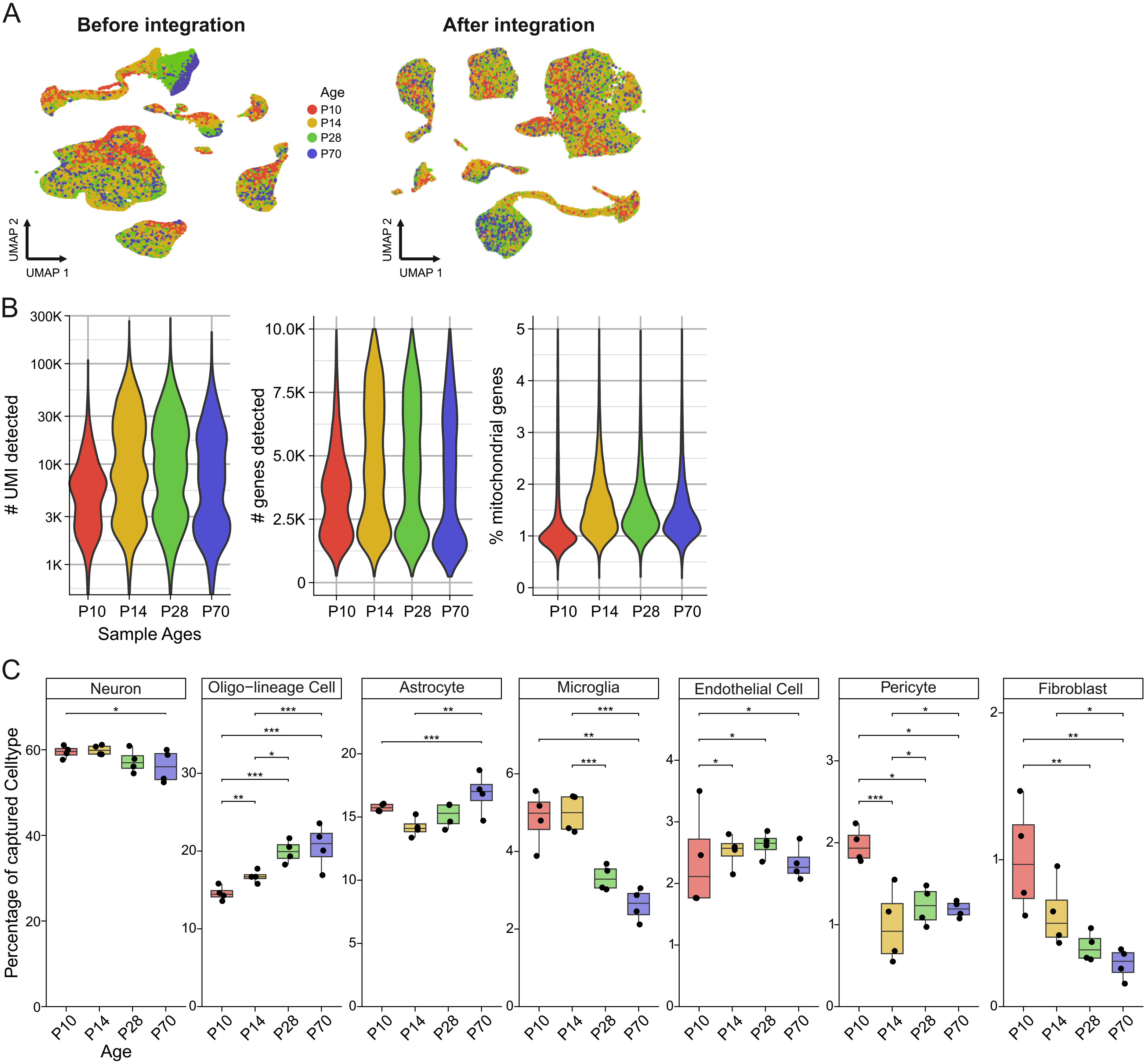


**Supp. Figure 1.** Integration and QC.
A) UMAP plot showing all cells over all animals before integration according to ages (Left) and after integration (Right). Note that the image on the right is the same as in Figure 1B.
B) # of UMIs detected (Left), # of genes detected (Middle) and % mitochondrial genes (Right) over each age group.
C) Sccomp analysis of cell type composition over sample ages. FDR: *<0.05; **<0.01; ***<0.001.

### Supplemental Figure 2 (related to Figure 2)

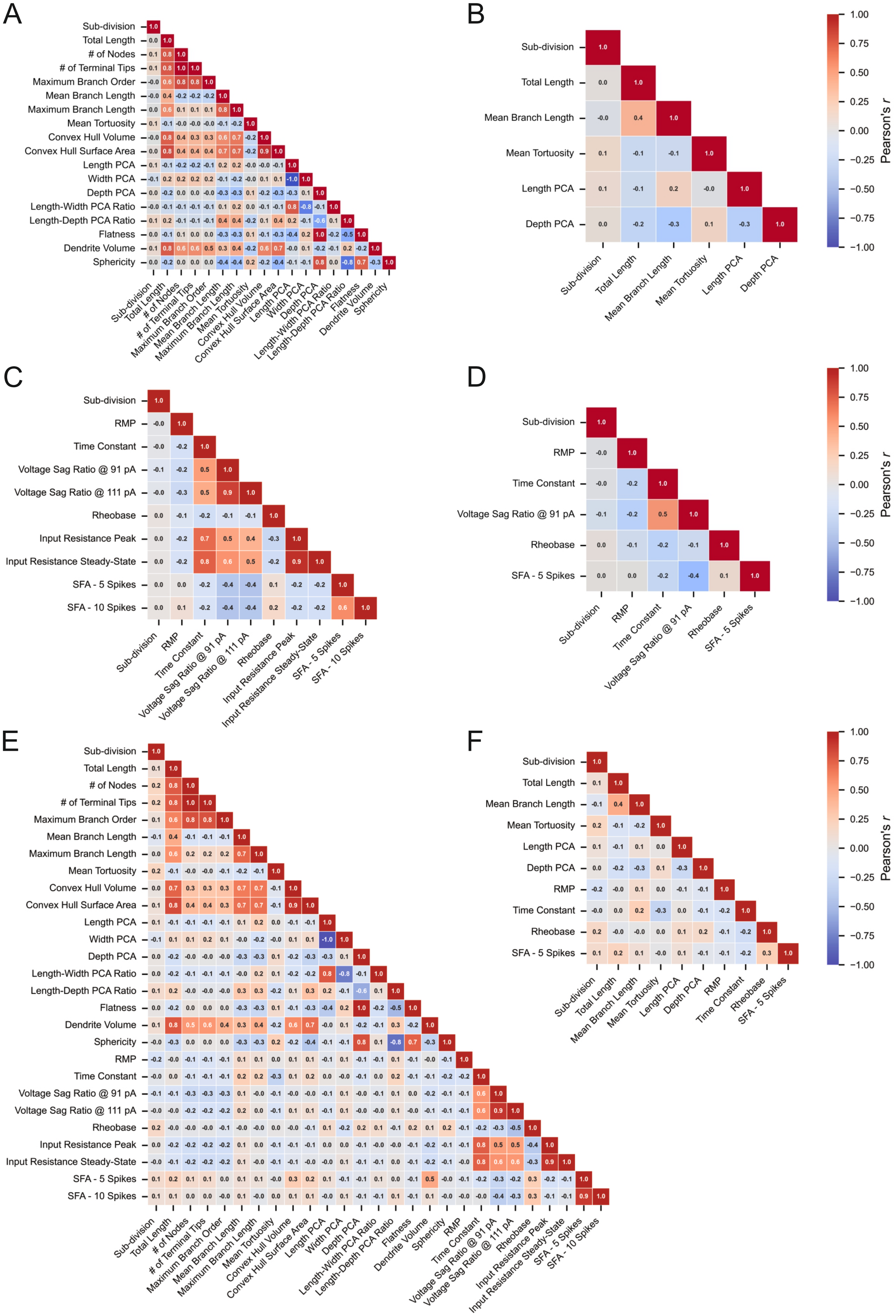



**Supp. Figure 2.** Correlation matrices for identifying informative features. Heatmaps showing correlations between (A) electrophysiological, (C) morphological, and (E) a combination of electrophysiological and morphological features. To limit highly correlated features from skewing the cluster analysis, pairs of features with a Pearson’s $r \geq 0.60$ were identified, and only one feature from each pair was retained. This was repeated until all remaining features had a Pearson’s $r < 0.60$. Correlations among the resulting features are shown for the (B) electrophysiological, (D) morphological, and (F) combination of electrophysiological and morphological features.

### Supplemental Figure 3 (related to Figure 3)

A

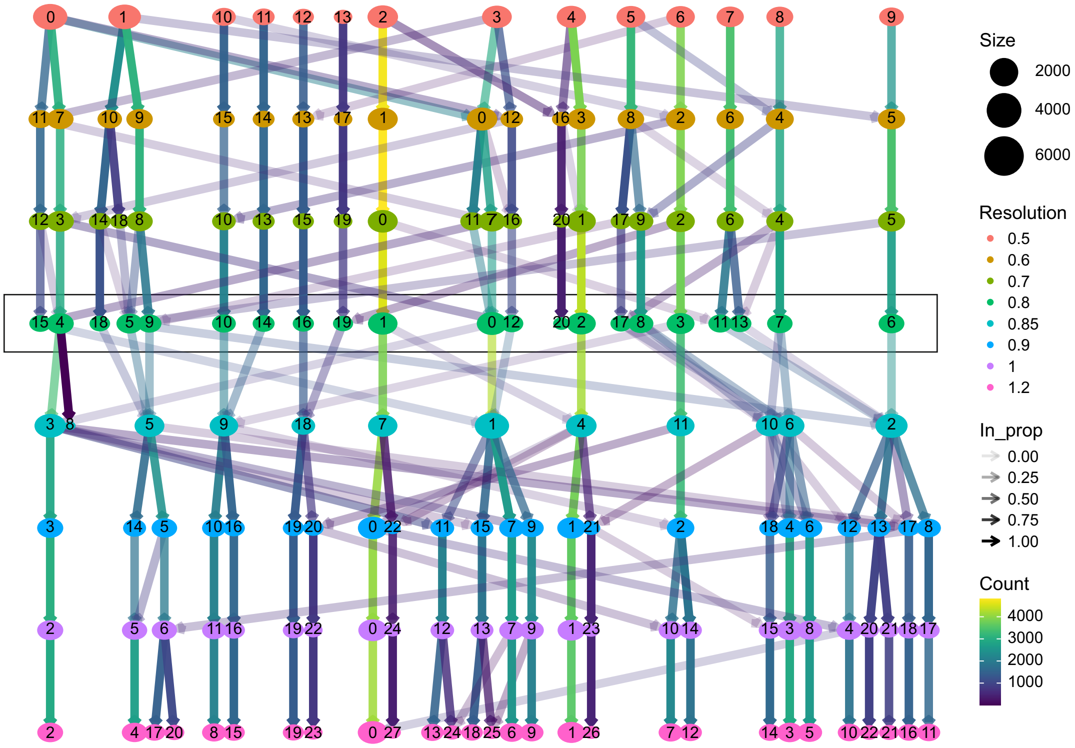



B

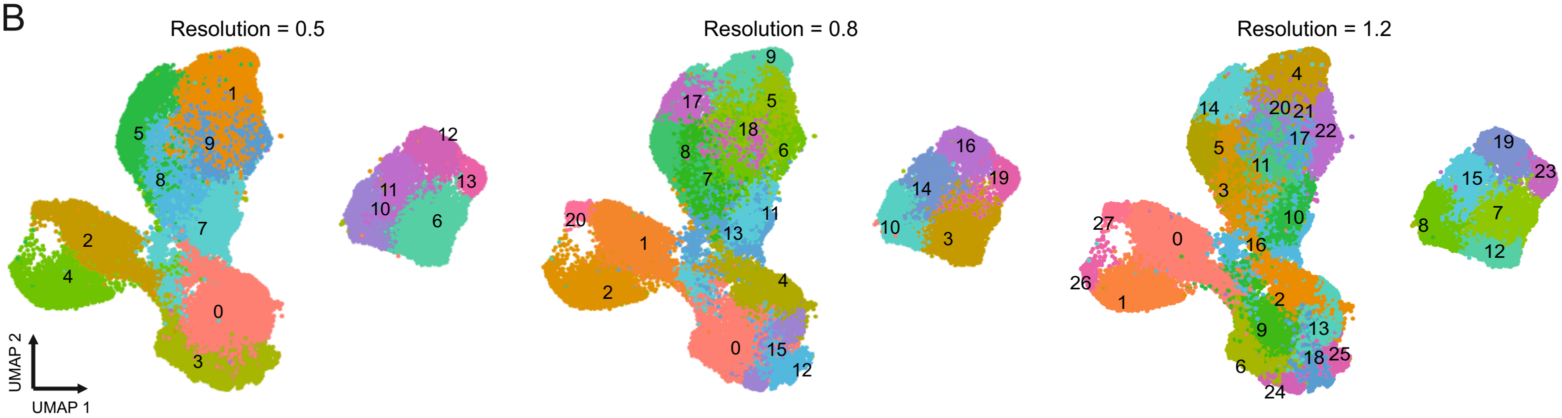



C

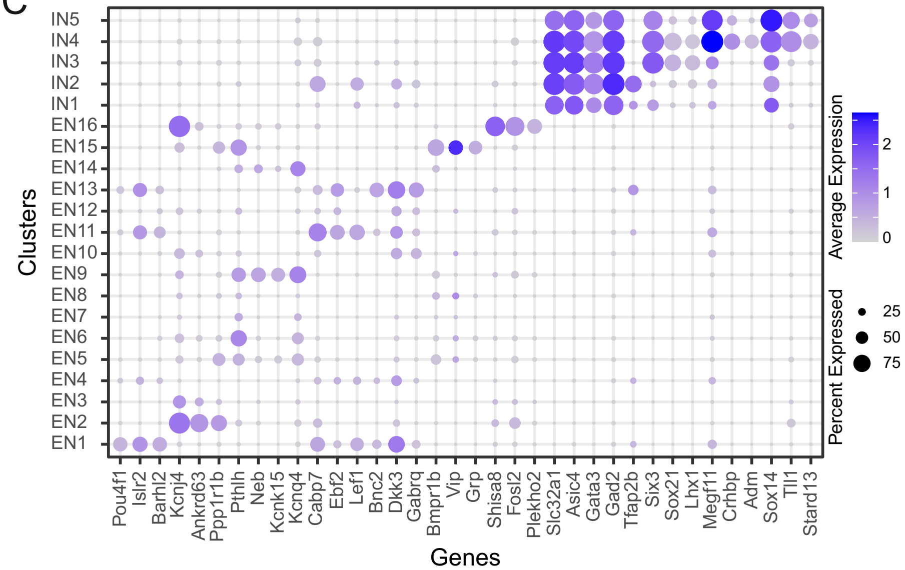



**Supp. Figure 3.** Resolution level for neuronal clustering

A) Clustree analysis of resolutions from 0.5 to 1.2. We see many cross overs before 0.8 (marked with a rectangle) and more stability after.

B) Examples of UMAP with clustering at 3 different resolutions. Note that the middle image is the same as in Figure 3A (without the EN/IN annotation).

C) Dot plot of the highest differentially expressed genes between clusters.

### Supplemental Figure 4 (related to Figure 3)

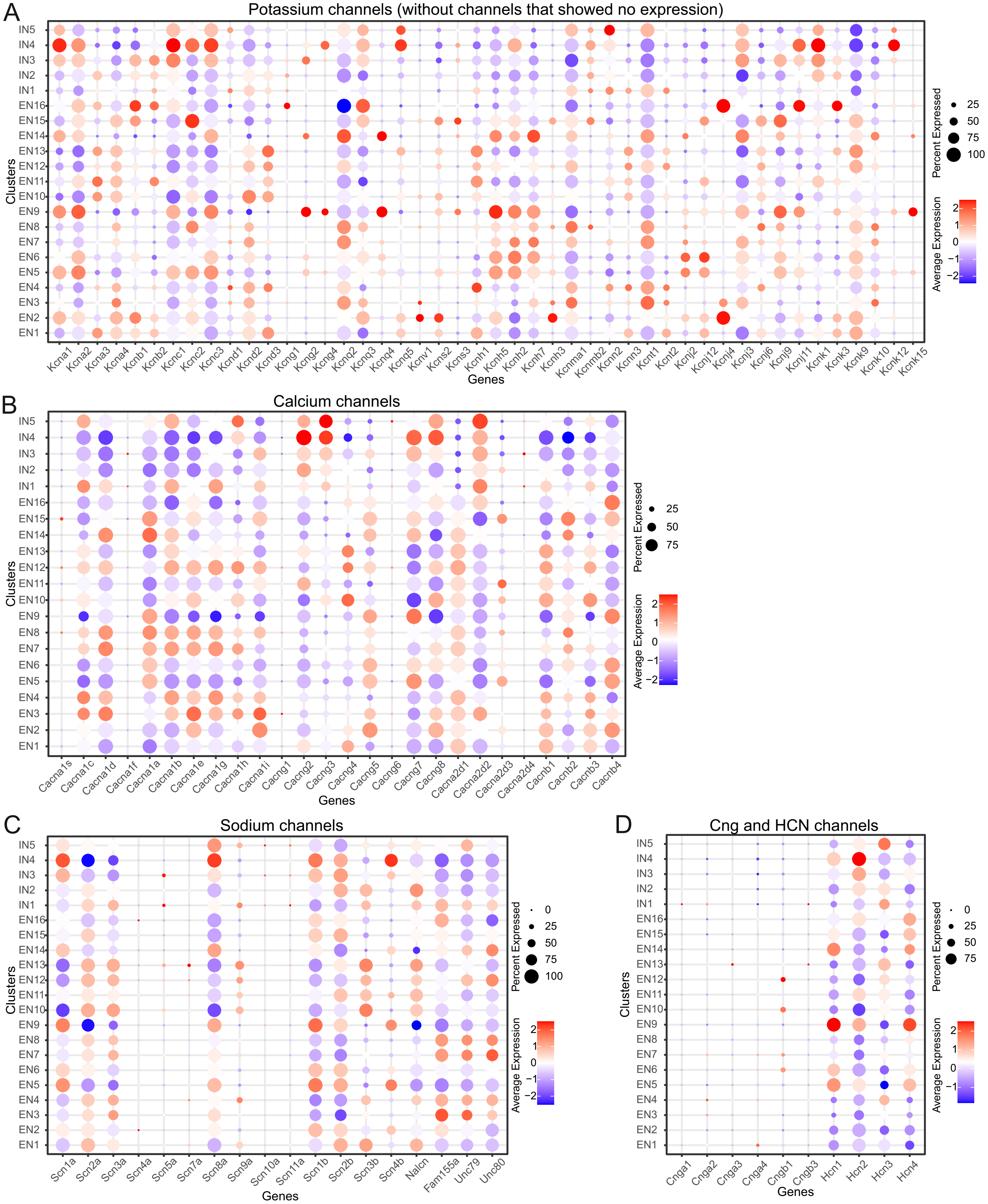

### Supplemental Figure 4 continued (related to Figure 3)

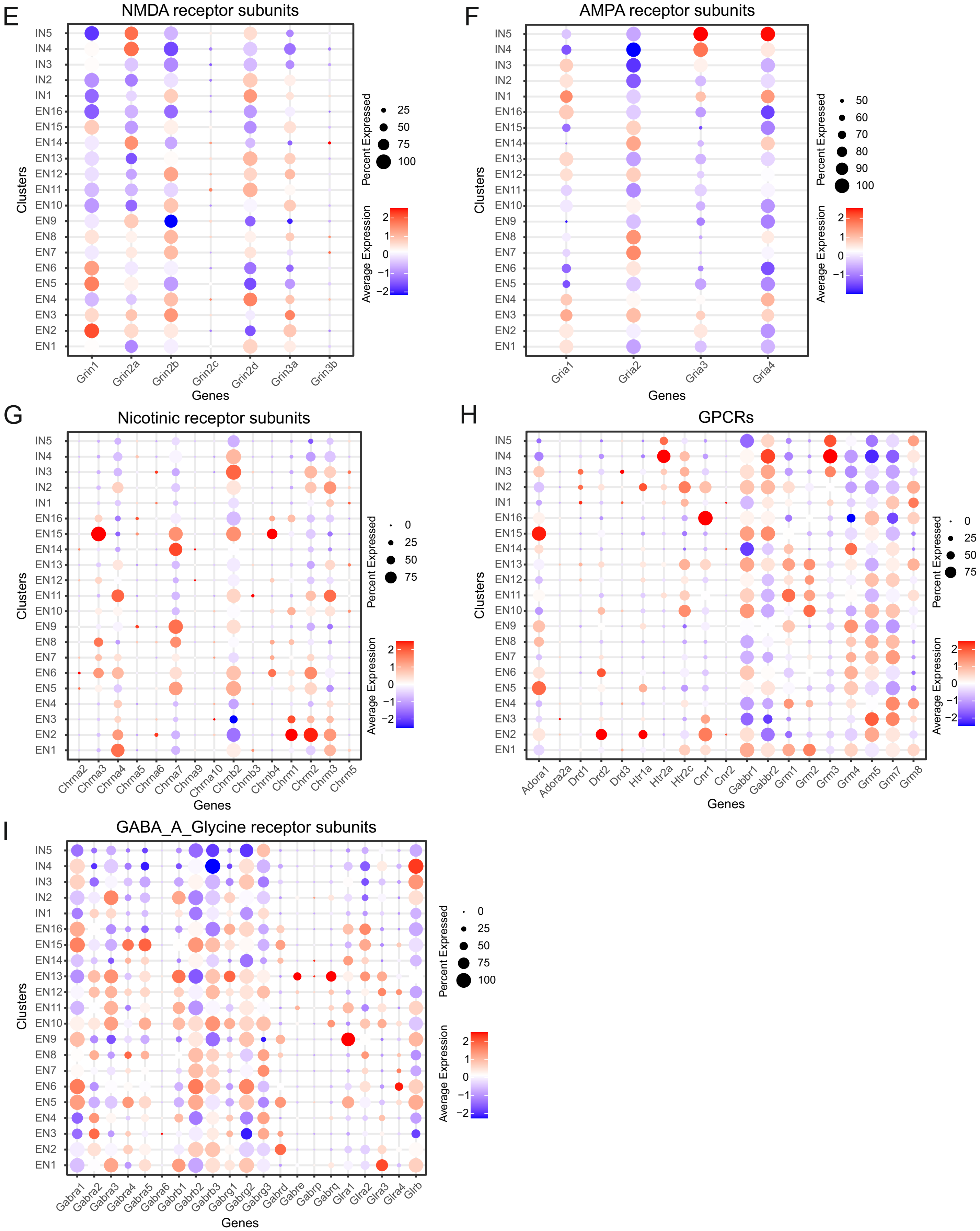



**Supp. Figure 4.** Expression of channels and receptors across neuronal clusters.
A-I) Dot plots showing channel and receptor relative expression over neuronal clusters (all ages combined).

### Supplemental Figure 5 (related to Figure 3)

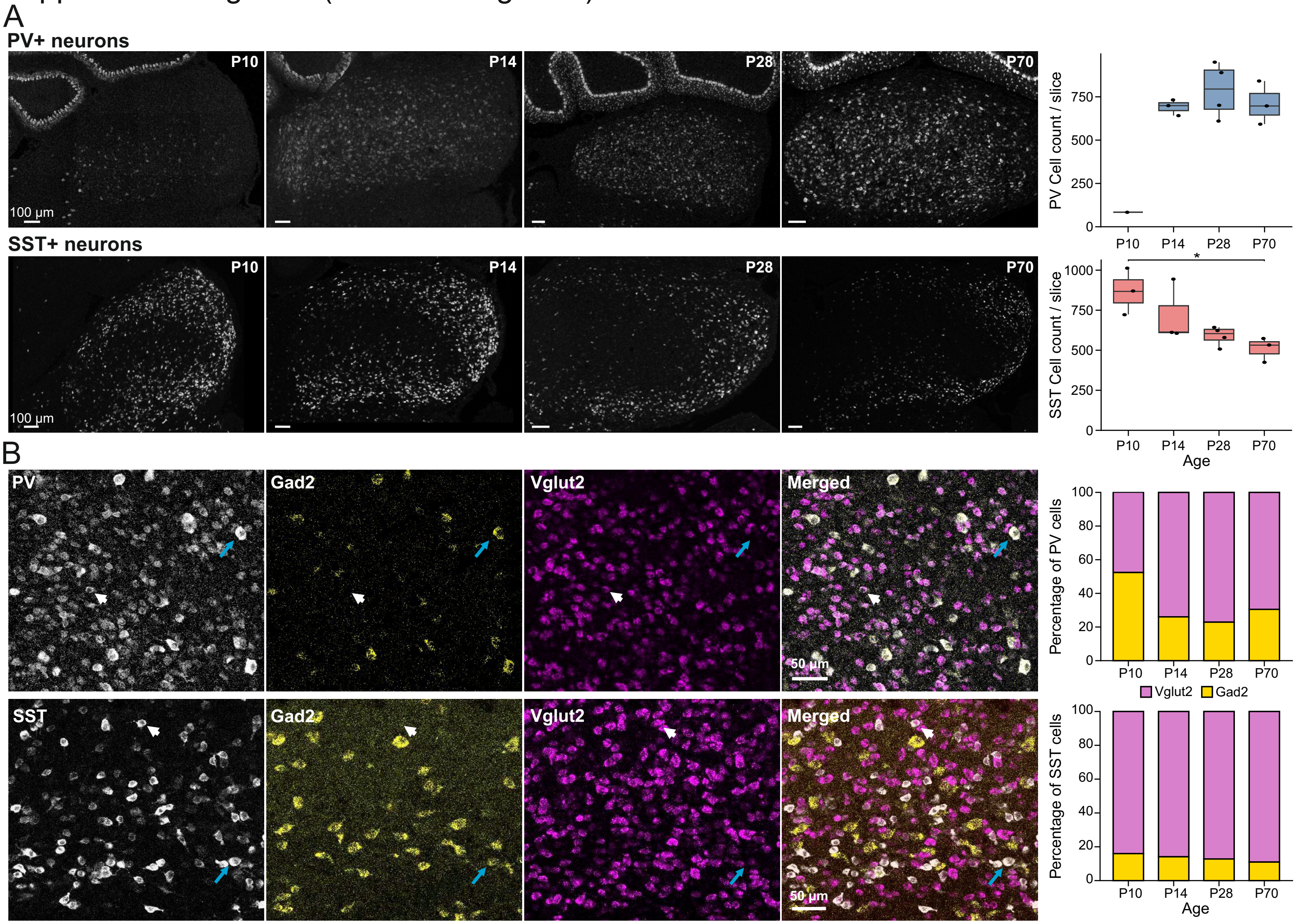



**Supp. Figure 5.** PV and SST neurons are both excitatory and inhibitory in the IC.

A) Fluorescent hybridization chain reaction against PV (Top) and SST (Bottom) at different developmental ages (indicated on each panel). Right, quantification of counts of each cell type per slice over the different ages. Kruskal-Wallis; *p_adj < 0.05.

B) Magnified example images showing the overlap of PV (Top) or SST (Bottom) with Gad2 (blue arrow) or Vglut2 (white arrowhead), indicative of inhibitory and excitatory, respectively. Right, proportion of cells overlapping with each marker over ages.

For PV: 2-4 slices from n= P10: 1 F; P14: 3 M; P28: 1F, 3M; P70: 1F, 2M.

For SST: 2-4 slices from n= P10: 1F, 2M; P14: 2F, 1M; P28: 1F, 3M; P70: 1F, 2M.

### Supplemental Figure 6 (related to Figure 3)

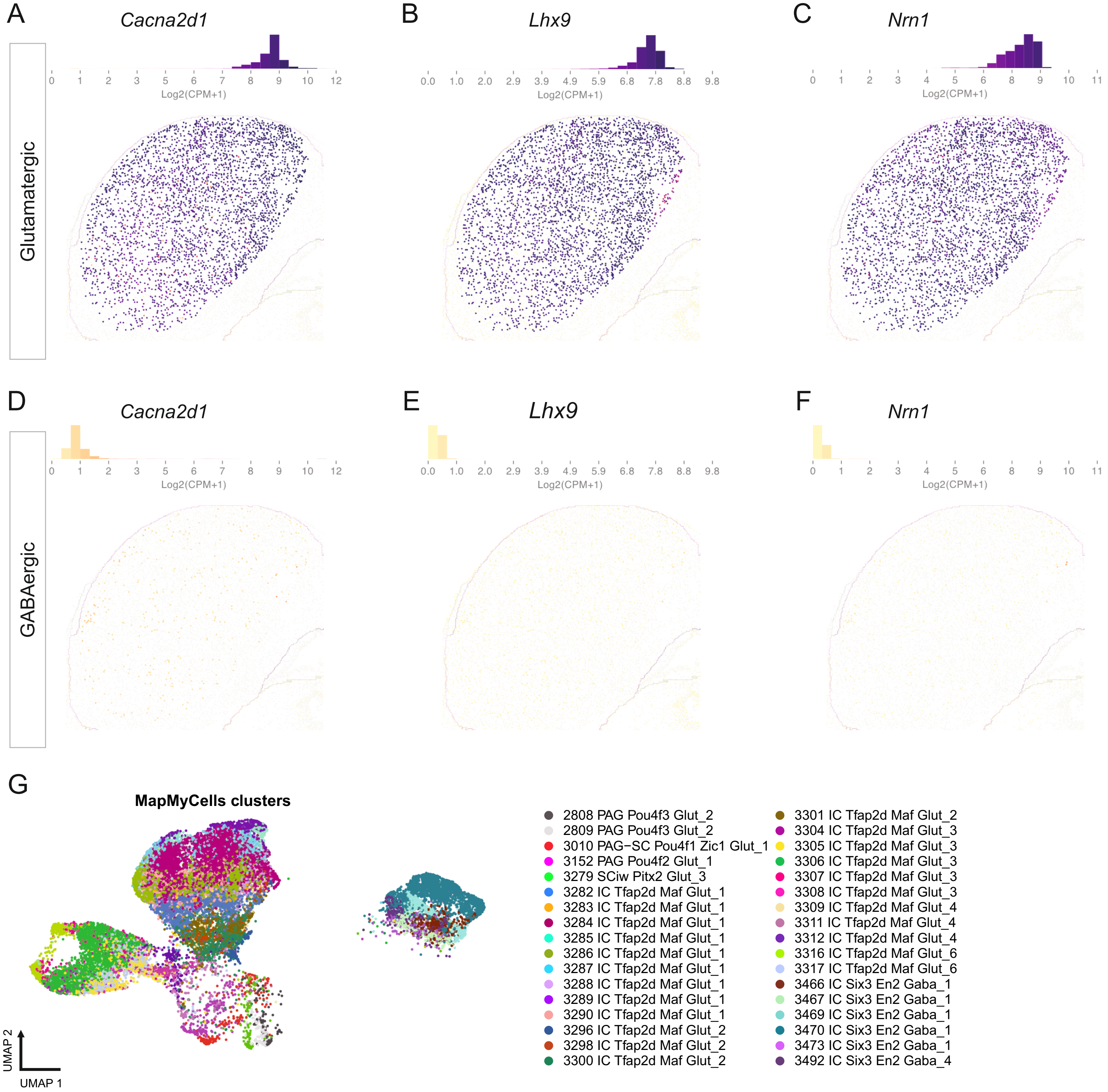


**Supp. Figure 6: Data from the Allen Brain Cell Atlas confirm that Cacna2d1, Lhx9, and Nrn1 are primarily expressed in glutamatergic neurons in the IC.** (A-C) Top: histograms showing the distribution of IC glutamatergic neurons based on their Log2 expression of Cacna2d1 (A), Lhx9 (B), and Nrn1 (C). Bottom: Plots showing IC glutamatergic neurons color-coded by candidate gene expression level within a representative section containing the IC. (D-F) Data as in A-C but showing low expression levels of the candidate marker genes among IC GABAergic neurons. Plots were generated using the Allen Brain Cell Atlas with the "Allen MERFISH-C57BL6J-638850 with Imputed Genes + Reconstructed Coordinates" dataset (Zhang et al., 2023). The Allen Mouse Common Coordinate Framework (2020 Version) filter was set to include only IC neurons, and the Neurotransmitter Type filter was set to "Glut" or "GABA" for A-C and D-F, respectively. Histograms and neuron location plots are color-coded by the Log2 expression level of the counts per million (CPM) expressed reads of each candidate marker gene. Representative sections correspond to section 17 of the Allen Imputed Genes dataset. G) Hierarchical correlation mapping using MapMyCells with cluster annotation according to Yao et al., 2023.

### Supplemental Figure 7

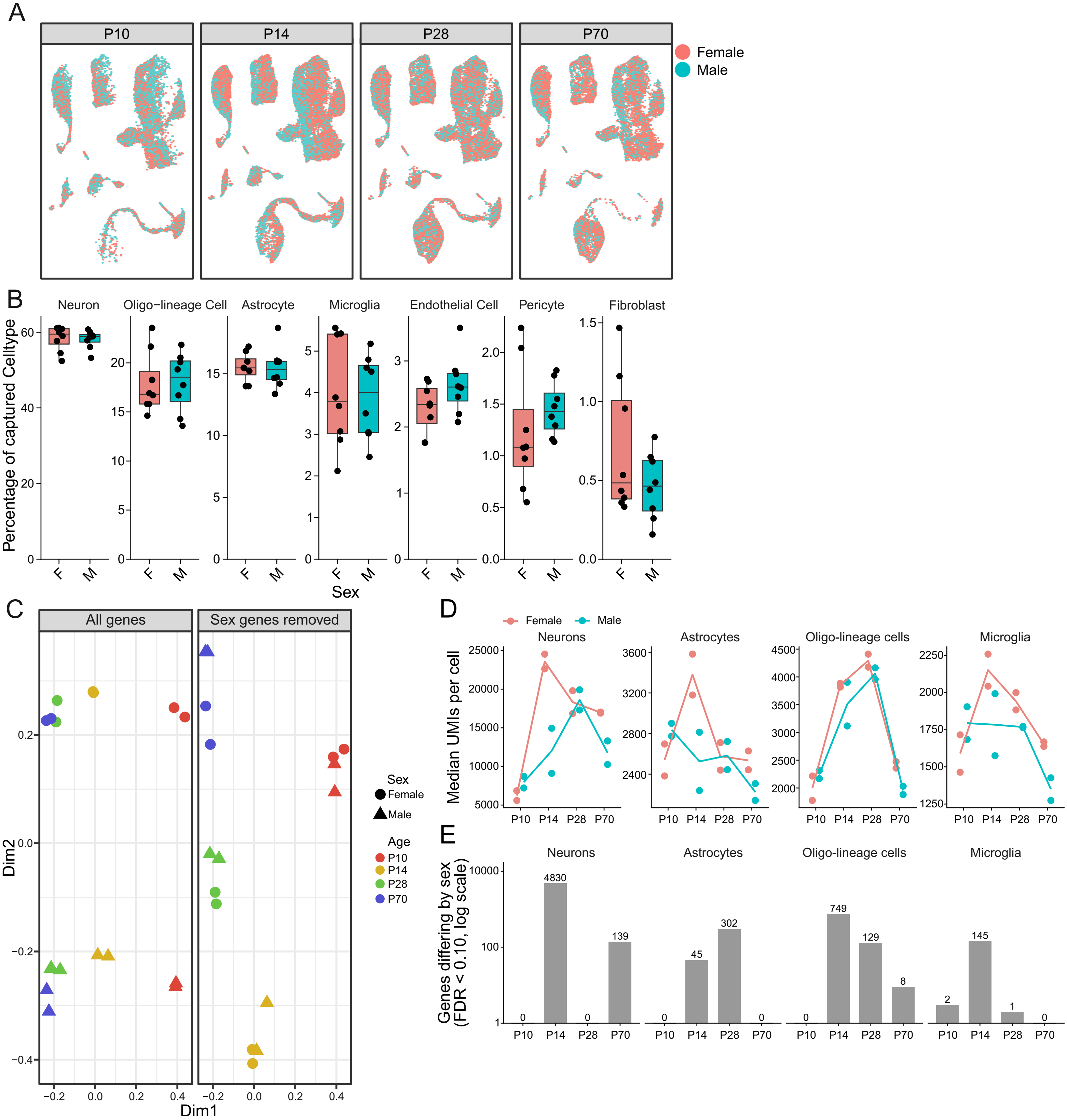



**Supp. Figure 7.** Sex differences analysis in IC cells

A) UMAP showing female and male cells over the different developmental ages.

B) Composition of female and male cells within each subtype. No significant differences were found with Sccomp (FDR>0.05).

C) Multidimensional scaling plot showing the distribution of each sample separated by age and sex on the first two dimensions, for all genes (left) and after removal of sex-linked genes (right).

D) Median number of UMIs per cell for each animal, by age and sex, in each cell type. Lines connect the mean of the two animals of each sex.

E) Number of autosomal genes differing between sexes within each age (FDR < 0.10; $n = 2$ per sex). The large number of differences at P14 coincides with higher sequencing depth in female than male samples at this age and was therefore not interpreted as a sex difference.
